# Mitochondria convert oxidative stress into localized MAPK signaling that drives ferritinophagy-dependent ferroptosis in glioblastoma

**DOI:** 10.64898/2026.12.13.773640

**Authors:** Karthikeyan Subburayan, Faisal Thayyullathil, Siraj Pallichankandy, Anees Rahman Cheratta, Ameer Alakkal, Asma Al Nuaimi, Mehar Sultana, Nizar Drou, Muhammad Arshad, Sneha Thomas, Loganathan Palanikumar, Mazin Magzoub, Sehamuddin Galadari

**Author notes:** Correspondence: Sehamuddin Galadari.

## Abstract

Ferroptosis is an iron-dependent form of regulated cell death driven by lipid peroxidation, and inducing it is an attractive strategy against therapy-resistant glioblastoma. How mitochondrial stress is converted into a ferroptotic signal remains unclear. Here we show that mitochondria convert oxidative stress into localized MAPK signaling. Ferroptosis inducers rapidly raise mitochondrial reactive oxygen species (mitoROS), mitochondrial ferrous iron, and lipid peroxidation. Mitochondrial ROS drive VDAC1 oligomerization and permeability transition pore opening, activating JNK, p38, and MEK-ERK. Pharmacological or genetic blockade of MAPK signaling, VDAC1 oligomerization, or pore opening preserves mitochondrial function and limits iron accumulation, lipid peroxidation, and cell death, whereas enforced MAPK activation sensitizes cells to ferroptosis. Activated JNK and p38 accumulate on mitochondria and further amplify mitoROS, forming a feed-forward loop. This loop promotes NCOA4-dependent ferritinophagy, with increased mitochondria-lysosome proximity accompanying ferritin turnover near mitochondria; ferritin degradation releases the labile iron that executes ferroptosis. In xenograft models, the ferroptosis inducer imidazole ketone erastin suppresses tumor growth, and mitoROS scavenging attenuates this effect. Mitochondria therefore act as signaling hubs integrating MAPK activation, ferritinophagy, and lipid peroxidation, and this circuit offers a route to potentiating ferroptosis in glioblastoma.

## Introduction

Ferroptosis is a regulated form of cell death driven by iron-dependent peroxidation of membrane phospholipids, and it has been implicated in neurodegeneration, ischemia-reperfusion injury, and cancer^1,2^. It is induced experimentally by erastin, which inhibits the system Xc^−^ cystine/glutamate antiporter, or by (1*S,*3*R*)-RSL3 (hereafter RSL3) and ML210, which inactivate glutathione peroxidase 4 (GPX4) and potentially other selenoproteins; both routes disable phospholipid hydroperoxide clearance and allow toxic lipid hydroperoxides to accumulate^1–3^. Rather than a linear biochemical cascade, ferroptosis is now understood as a multifaceted stress response in which several organelles and signaling systems determine whether oxidative damage is contained or propagated^4–6^. Autophagy and lysosomal degradation are central to this decision: nuclear receptor coactivator 4 (NCOA4)-mediated ferritinophagy delivers ferritin to lysosomes for degradation, expanding the labile iron pool that sustains Fenton chemistry and lipid peroxidation^5–7^. Which upstream signaling networks govern this process, however, remains largely undefined, and defining them is a route to controlling ferroptotic vulnerability therapeutically^6,8,9^.

Glioblastoma (GBM) is a compelling setting in which to pursue this question. It remains almost uniformly lethal despite maximal resection, radiotherapy, and temozolomide, and its resistance to apoptosis-directed therapy has motivated interest in non-apoptotic death programs^10^. GBM cells are metabolically distinguished by high iron uptake and a reliance on glutathione-dependent antioxidant defense, features that in principle render them susceptible to ferroptosis induction^11^. In previous work in GBM cells, we identified stress-response signaling genes induced during RSL3-triggered ferroptosis, including *PAWR, POR, KEAP1, HMOX1*, and *ATF3,* and found that the mitogen-activated protein kinase (MAPK) pathway is a prominent signaling hub in this response^6^.

MAPKs are conserved serine/threonine kinases that regulate proliferation, differentiation, survival, and cell death. The major module comprises extracellular signal-regulated kinases (ERK1/2), c-Jun N-terminal kinases (JNK1/2/3), and p38 (p38α-δ) MAPKs^12^. ERK signaling is classically linked to mitogenic responses, whereas JNK and p38 are activated by cellular stress and can drive growth arrest or death^13^. Both the RAS-RAF-MEK-ERK pathway and the stress-responsive ASK1-p38 signaling have been implicated in ferroptotic sensitivity through effects on labile iron accumulation and lipid peroxidation^14–16^. What these studies leave open is where in the cell the relevant signaling occurs, and how these distinct MAPK modules are coupled to mitochondrial dysfunction and to the autophagic machinery that supplies iron for ferroptotic execution.

Ferroptosis requires coordinated changes in redox homeostasis, iron metabolism, lipid remodeling, and cellular energetics^17^. Although lethal peroxidation ultimately compromises plasma membrane and organelle integrity, several compartments-the endoplasmic reticulum, Golgi, peroxisomes, lysosomes, and mitochondria-can initiate or propagate lipid oxidative damage^17–19^. Mitochondria are of particular interest because oxidative phosphorylation and electron transport chain activity make them a major source of reactive oxygen species (ROS)^20–23^, and mitochondria-targeted antioxidants such as MitoTEMPO and mitoquinone (MitoQ) attenuate ferroptosis triggered by cysteine deprivation, erastin, or RSL3, while mitochondrial GPX4 restrains local peroxidation^24–28^. Their contribution is nonetheless contested: mitochondrial function is required when cystine import is blocked but reportedly dispensable when GPX4 is inhibited directly^29^, leaving the coupling between mitochondrial stress and ferroptotic execution genuinely uncertain.

The voltage-dependent anion channel (VDAC) is an outer mitochondrial membrane channel that controls metabolite and ion exchange with the cytosol^30^. VDAC1, the most abundant isoform, interacts with multiple survival and death regulators, and recent evidence indicates that its oligomerization promotes ferroptotic sensitivity^14,26,31^. VDAC1 remodeling is closely linked to opening of the mitochondrial permeability transition pore (mPTP), a high-conductance channel whose sustained activation causes membrane depolarization, matrix swelling, bioenergetic collapse, and release of intermembrane-space proteins^32^. Mitochondrial ROS (mitoROS), calcium, and iron overload can each trigger mPTP opening, yet what regulates VDAC1 oligomerization and mPTP dynamics during ferroptosis- and what lies downstream of them- has not been established. Mitochondrial function is further shaped by physical contacts with neighboring organelles.

Mitochondria-lysosome contact sites (MLCs) mediate bidirectional communication that coordinates mitochondrial dynamics, organelle quality control, and inter-organelle metabolite and iron exchange^33,34^, and have been implicated in ferroptosis through BDH2-dependent transfer of Fe²⁺ from lysosomes to mitochondria^35^. Whether these contacts also operate in the opposite direction, governing ferritin trafficking and lysosomal ferritin degradation and thereby coupling mitochondrial stress to ferritinophagy, remains unknown.

Here, we show that mitoROS coordinates MAPK signaling through VDAC1 oligomerization and mPTP opening to drive ferritinophagy-dependent ferroptosis in GBM cells. Erastin and RSL3 activate the JNK, p38, and MEK-ERK modules; during ferroptotic stress, and activated JNK and p38 accumulate in the mitochondria. These events form a feed-forward circuit in which mitoROS-driven VDAC1 oligomerization and mPTP opening promote mitochondrial MAPK signaling, which in turn amplifies mitoROS and enhances NCOA4-dependent ferritinophagy, labile iron accumulation, lipid peroxidation, and ferroptotic execution. We further identify that mitochondria-lysosome proximity increases during ferroptosis. Together, these findings define a mitoROS-VDAC1-mPTP-MAPK axis linking mitochondrial remodeling to ferritinophagy and identify points to modulate ferroptotic vulnerability in GBM.

## Results

### MAPK signaling cascades are activated during ferroptosis

Transcriptomic profiling of RSL3-treated GBM cells (GSE267823) revealed enrichment of ferroptosis- and cell death-related pathways, with the MAPK network emerging as a prominent signaling hub^6^ (Supplementary Fig. 1a). Because the functional contribution of MAPK signaling to ferroptotic execution remains incompletely defined, we asked whether the major MAPK subfamilies-JNK, p38, and ERK-are activated during ferroptosis. Time-course analysis showed that RSL3 induced robust phosphorylation of JNK1/2 (Thr183/Tyr185), p38 (Thr180/Tyr182), and ERK1/2 (Thr202/Tyr204), together with phosphorylation of MEK1/2 (Ser217/221), upstream of ERK (Supplementary Fig. 1b, c).

We next asked whether this response was specific to RSL3 or shared by inducers acting through distinct mechanisms. Erastin, which inhibits system Xc−, and ML210, which covalently inactivates GPX4, each produced time-dependent phosphorylation of JNK, p38, and ERK, and erastin also induced MEK phosphorylation, with total proteins levels unchanged (Supplementary Fig. 1d, e). Independent transcriptomic analysis of erastin-treated A172 cells likewise showed enrichment of genes belonging to the broader MAPK network (Supplementary Fig. 1f-h).

To determine where MAPK activation sits relative to the ferroptotic execution machinery, we blocked lipid peroxidation and iron accumulation upstream. Suppressing lipid hydroperoxide accumulation with ferrostatin-1 (Fer-1) or liproxstatin-1 (Lip-1) (Supplementary Fig. 1i, j) markedly reduced erastin-induced phosphorylation of JNK, p38, and MEK-ERK, and RSL3-induced phosphorylation of JNK and p38 (Supplementary Fig. 1k-m). Chelating labile iron with deferoxamine (DFO) or ciclopirox similarly reduced erastin-induced phosphorylation of JNK, p38, and ERK (Supplementary Fig. 1n, o). MAPK activation therefore depends on lipid peroxidation and, in erastin-treated cells, on labile iron, placing these kinases downstream of the initiating oxidative event. Mechanistically distinct inducers therefore converge on JNK, p38, and MEK-ERK, positioning MAPK signaling as a candidate amplifier of an established ferroptotic signal.

### Activation of MAPK signaling promotes ferroptosis sensitivity

Given this robust MAPK activation, we tested whether MAPK activity is required for ferroptosis, using pharmacological and genetic loss-of-function together with gain-of-function approaches. Inhibition of individual MAPK branches using SP600125 (JNK), SB202190 (p38), and U0126 (MEK-ERK) suppressed erastin-induced phosphorylation of the respective targets (Supplementary Fig. 2a-c). Each inhibitor attenuated the erastin-induced loss of GPX4 (Fig. 1a-c) and prevented accumulation of redox-active labile iron, measured as restoration of Phen Green SK fluorescence after erastin or RSL3 treatment (Fig. 1d and Supplementary Fig. 2d). Consistent with these effects, inhibition of JNK, p38, or MEK-ERK reduced lipid peroxidation and protected cells from ferroptotic death (Fig. 1e, f and Supplementary Fig. 2e, f). Because kinase inhibitors are prone to off-target activity, we tested structurally unrelated compounds against the same and adjacent nodes: JNK-IN-8 (JNK), SB203580 (p38), NQDI-1 (ASK1), and trametinib (MEK1/2). Each reduced erastin-induced cell death (Supplementary Fig. 2g, h), supporting involvement of multiple MAPK nodes in ferroptotic sensitivity. Reciprocally, Fer-1, Lip-1, DFO, and ciclopirox each reduced erastin- and RSL3-induced phosphorylation of JNK, p38, and MEK-ERK (Supplementary Fig. 1f-o), indicating that MAPK activity both drives and is sustained by labile iron accumulation and lipid peroxidation.

**Fig. 1.**
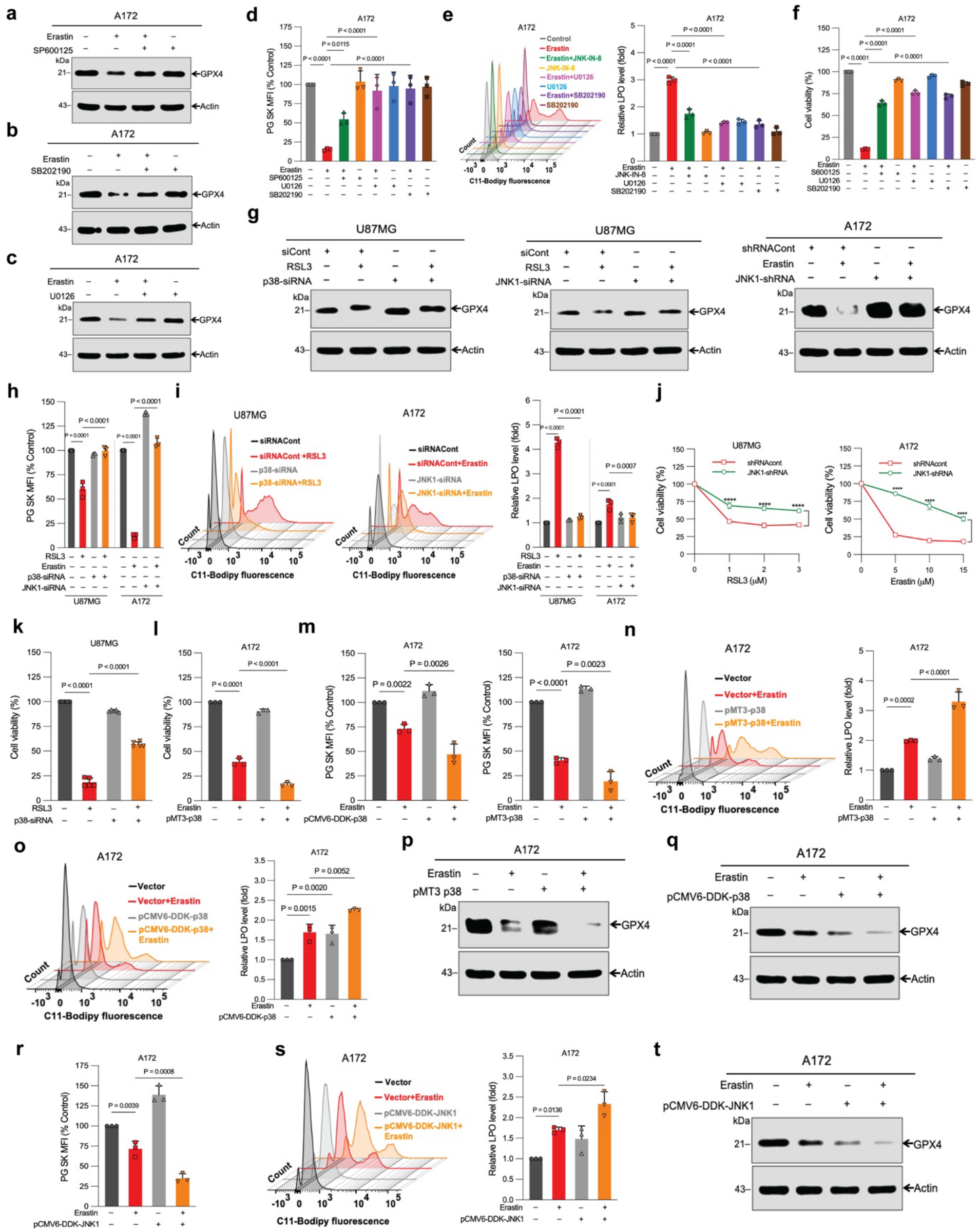
MAPK signaling is required for ferroptotic execution in GBM cells. **a-f** A172 cells were treated with Erastin (10 µM, 24 h) with or without SP600125 (JNK, 15 µM) or JNK-IN-8 (JNK, 1 µM), SB202190 (p38, 20 µM), or U0126 (MEK1/2/ERK, 15 µM). **a-c** Immunoblot analysis of GPX4; **d** Labile iron pool (LIP) measured by flow cytometry after PG SK staining; the probe is quenched by Fe²⁺, so lower fluorescence indicates a larger LIP. Data are expressed as a percentage of untreated control. Reduced PG SK fluorescence indicates an increased LIP. **e** Lipid peroxidation assessed with C11-BODIPY 581/591: representative histograms (left) and quantification of the oxidized:reduced ratio (right). **f** Cell viability (MTT assay). **g**-**k** U87MG cells were transfected with siRNA targeting p38α (MAPK14) or JNK1, or stably transduced with shJNK1 (A172), each alongside non-targeting controls, then treated with RSL3 (2 µM, 3 h) or erastin (10 µM, 24 h). **g** GPX4 immunoblot. **h** LIP. **i** Lipid peroxidation, as in **e**. **j**, **k** Cell viability. **l**-**q** A172 cells were transfected with pMT3-p38 or pCMV6-DDK-p38, or empty vector, and treated with erastin (10 µM, 24 h). **l** Cell viability (pMT3-p38). **m** LIP (pCMV6-DDK-p38/pMT3-p38). **n**, **o** Lipid peroxidation in cells expressing pMT3-p38 (**n**) or pCMV6-DDK-p38 (**o**). **p**, **q** GPX4 immunoblot in cells expressing pMT3-p38 (**p**) or pCMV6-DDK-p38 (**q**). **r**-**t** A172 cells were transfected with pCMV6-DDK-JNK1 and treated with erastin (10 µM, 24 h). **r** LIP. **s** Lipid peroxidation. **t** GPX4 immunoblot. β-actin served as a loading control. Blots are representative of three independent experiments; uncropped images are provided in the Source Data file. Quantitative data are mean ± s.d. of *n* = 3 independent experiments. Significance was assessed by one-way ANOVA with Bonferroni’s post hoc test.

We next turned to genetic loss of function. siRNA-mediated depletion of p38 and siRNA- or shRNA-mediated knockdown of JNK1 reduced the abundance of their respective targets (Supplementary Fig. 2i-m). Silencing either kinase limited the erastin- and RSL3-induced loss of GPX4, suppressed labile iron accumulation and lipid peroxidation, and protected GBM cells from ferroptotic death (Fig. 1g-k and Supplementary Fig. 2k), reproducing the pharmacological results through an independent modality.

If MAPK activity is limiting for ferroptotic execution, raising it should have the opposite effect. We therefore overexpressed p38α from two independent constructs with different backbone and tag designs, pMT3-p38 and pCMV6-DDK-p38. DDK-tagged p38α migrated at ∼42 kDa, above endogenous p38, and was itself phosphorylated at Thr180/Tyr182; its expression increased total and phosphorylated p38 under basal and inducer-treated conditions (Supplementary Fig. 2n, o). pMT3-p38 sensitized cells to erastin-induced death (Fig. 1l), and both constructs enhanced labile iron accumulation, lipid peroxidation, and GPX4 loss in erastin-treated A172 cells (Fig. 1m-q). Reproduction of the iron, lipid peroxidation, and GPX4 phenotypes by two independently designed constructs argues against a vector-specific artifact. Expression of DDK-tagged JNK1, confirmed by DDK immunoblotting, likewise increased JNK phosphorylation at Thr183/Tyr185 and potentiated ferroptotic responses in erastin-treated A172 cells (Fig. 1r-t and Supplementary Fig. 2p, q). In U87MG cells, p38α or JNK1 expression enhanced the ML210-induced reduction in GPX4, and p38α expression alone reduced GPX4 in the absence of the inducer (Supplementary Fig. 2r, s). Combining p38 or JNK1 overexpression with erastin did not induce PARP cleavage or MLKL phosphorylation (Supplementary Fig. 2t, u), consistent with elevated MAPK activity enhancing sensitivity to ferroptosis specifically, without engaging canonical apoptotic or necroptotic effectors. Together, these results establish that JNK, p38, and MEK-ERK activity determine ferroptotic sensitivity in GBM cells.

### Iron-dependent oxidative stress and MAPK signaling form a reciprocal amplification loop

Oxidative stress is a central biochemical feature of ferroptosis^1,6,36–38^. Using the oxidation-sensitive probe DCFH-DA, we found that erastin and RSL3 increased probe oxidation in GBM cells (Fig. 2a, b). Pretreatment with the cysteine precursor N-acetylcysteine (NAC) and glutathione (GSH), the lipophilic vitamin E analog Trolox, or the catechol superoxide scavenger Tiron suppressed this signal (Fig. 2a, b), indicating that ferroptotic stimulation induces intracellular oxidative stress. Because lipid bilayers are highly susceptible to radical-mediated oxidation, we next examined whether Lip-1, a lipophilic radical-trapping antioxidant (RTA) and potent suppressor of lipid peroxidation, attenuates ferroptosis-associated intracellular oxidation. Lip-1 also reduced erastin- and RSL3-induced probe oxidation and markedly suppressed lipid peroxidation (Fig. 2c, d, and Supplementary Fig. 1i, j), linking intracellular oxidative stress to lipid peroxidation during ferroptosis. Similarly, DFO produced a comparable reduction (Fig. 2c, d), indicating that the oxidation detected here is iron-dependent.

**Fig. 2.**
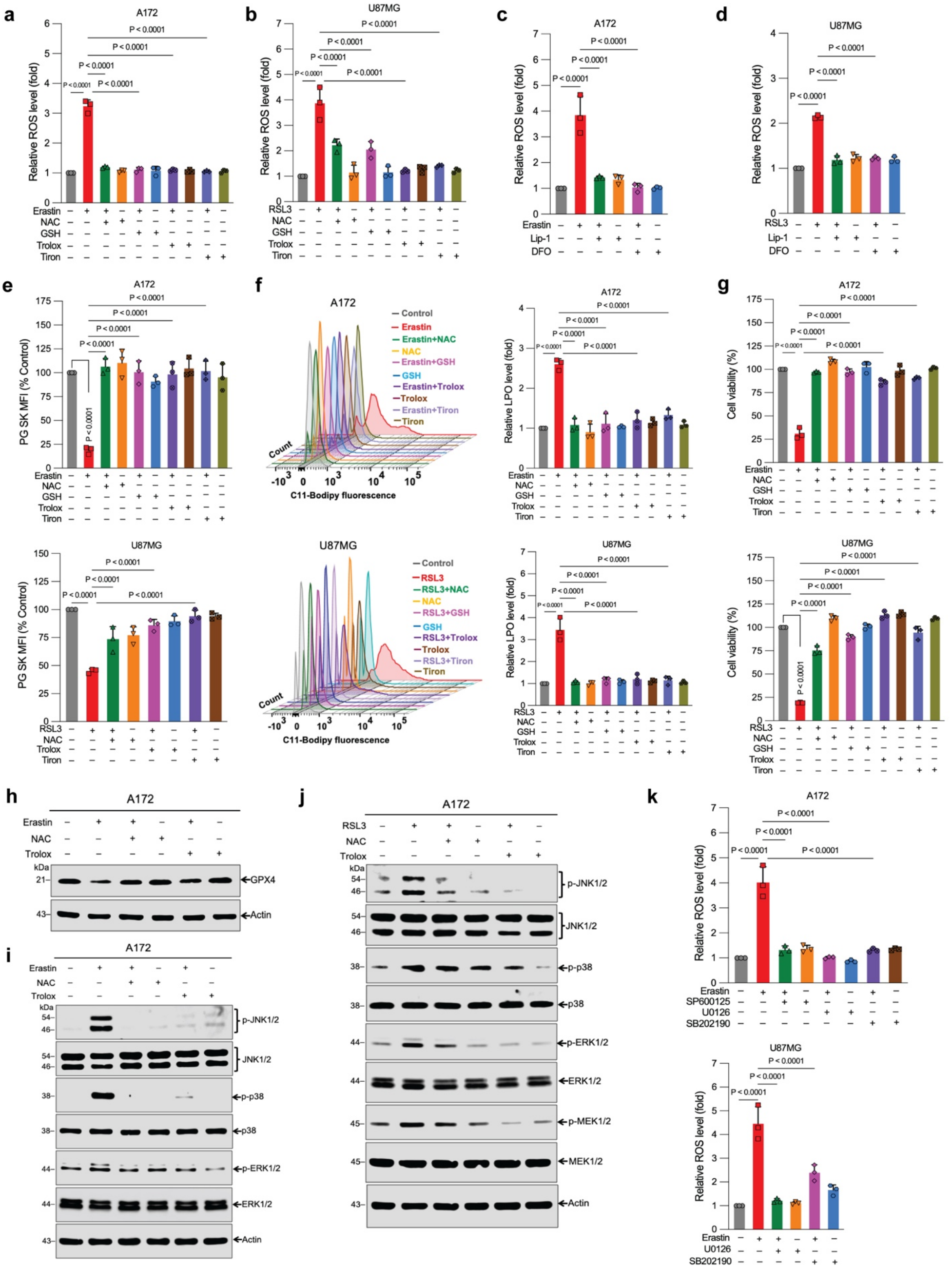
Oxidative stress and MAPK signaling are reciprocally coupled during ferroptosis. **a**, **b** Cellular probe oxidation measured by a multimode plate reader after DCFH-DA staining in A172 and U87MG cells, pretreated for 1 h with NAC (2.5 mM), GSH (2.5 mM), Trolox (1 mM) or Tiron (1 mM) and then treated with erastin (10 µM, 24 h) or RSL3 (2 µM, 3 h). **c, d** DCFH-DA oxidation in A172 and U87MG cells treated with erastin or RSL3 as in **a, b**, with or without Lip-1 (1 µM) or DFO (100 µM). **e**-**g** GBM cells pretreated with NAC, GSH, Trolox, or Tiron as in **a** and treated with erastin (10 µM, 24 h) or RSL3 (2 µM, 3 h). **e** Labile iron pool (LIP), measured by flow cytometry after PG SK staining; the probe is quenched by Fe²⁺, so lower fluorescence indicates a larger LIP. Data are expressed as a percentage of untreated control. **f** Lipid peroxidation assessed with C11-BODIPY 581/591: representative histograms (left) and quantification of the oxidised:reduced ratio (right). **g** Cell viability (MTT assay). **h**-**j** A172 cells pretreated with NAC (2.5 mM) or Trolox (1 mM) and treated with erastin (10 µM, 24 h; **h**, **i**) or RSL3 (2 µM, 3 h; **j**). **h** Immunoblot analysis of GPX4. **i**, **j** Immunoblot analysis of phosphorylated and total JNK, p38, ERK1/2 and MEK1/2. **k** DCFH-DA oxidation in GBM cells treated with erastin (10 µM, 24 h) with or without SP600125 (JNK, 15 µM), SB202190 (p38, 20 µM) or U0126 (MEK1/2, 15 µM). DCFH-DA reports cellular oxidation without selectivity for a defined species. β-actin served as a loading control; blots are representative of three independent experiments, and uncropped images are available in the Source Data file. Quantitative data are mean ± s.d. of *n* = 3 independent experiments. Significance was assessed by one-way ANOVA with Bonferroni’s post hoc test.

We next asked whether limiting oxidative stress alters downstream ferroptotic responses. NAC, GSH, Trolox, and Tiron each suppressed erastin- or RSL3-induced labile iron accumulation, lipid peroxidation, and cell death (Fig. 2e-g). NAC and Trolox also preserved GPX4 protein levels following erastin treatment (Fig. 2h). Because NAC and GSH restore the cysteine and glutathione pools that erastin depletes, their protection is expected on substrate grounds alone; the thiol-independent antioxidants Trolox and Tiron produced the same outcomes, and the effects held for RSL3. Together, these results indicate that oxidative stress is required for iron accumulation, lipid peroxidation, and ferroptosis rather than merely accompanying them.

Because ROS are well-established activators of MAPK signaling, we asked whether oxidative stress drives the MAPK activation characterized above. NAC or Trolox reduced erastin- and RSL3-induced phosphorylation of JNK, p38, ERK, and MEK (Fig. 2i, j, and Supplementary Fig. 3). Conversely, inhibition of JNK, p38, or MEK-ERK with SP600125, SB202190, or U0126 significantly reduced probe oxidation following erastin or RSL3 exposure (Fig. 2k). MAPK signaling is therefore both a consequence and a cause of ferroptotic oxidative stress. Because DCFH-DA reports oxidation integrated across the cell, these experiments do not identify where the reinforcing signal originates.

### Mitochondrial-derived ROS amplify ferroptotic execution

Mitochondria are a major cellular source of ROS, and mitoROS have been implicated in ferroptosis^39,40^. Using the mitochondrial superoxide indicator MitoSOX Red, we detected increased fluorescence following erastin treatment in A172 cells by flow cytometry, and NAC, GSH, Trolox, and Tiron each suppressed this increase (Supplementary Fig. 4a and b). To test the functional contribution of mitoROS, we used the mitochondria-targeted antioxidants MitoTEMPO and MitoQ, which accumulate in the mitochondrial matrix in a membrane-potential-dependent manner. Fluorescence microscopy showed mitoROS accumulation in RSL3-treated cells that was reduced by MitoTEMPO pretreatment (Fig. 3a) and subsequently confirmed quantitatively by flow cytometry (Supplementary Fig. 4c). Erastin-induced mitoROS were similarly reduced by MitoTEMPO and MitoQ (Supplementary Fig. 4d), supporting the ability of these compounds to limit ferroptosis-associated mitochondrial oxidation.

**Fig. 3.**
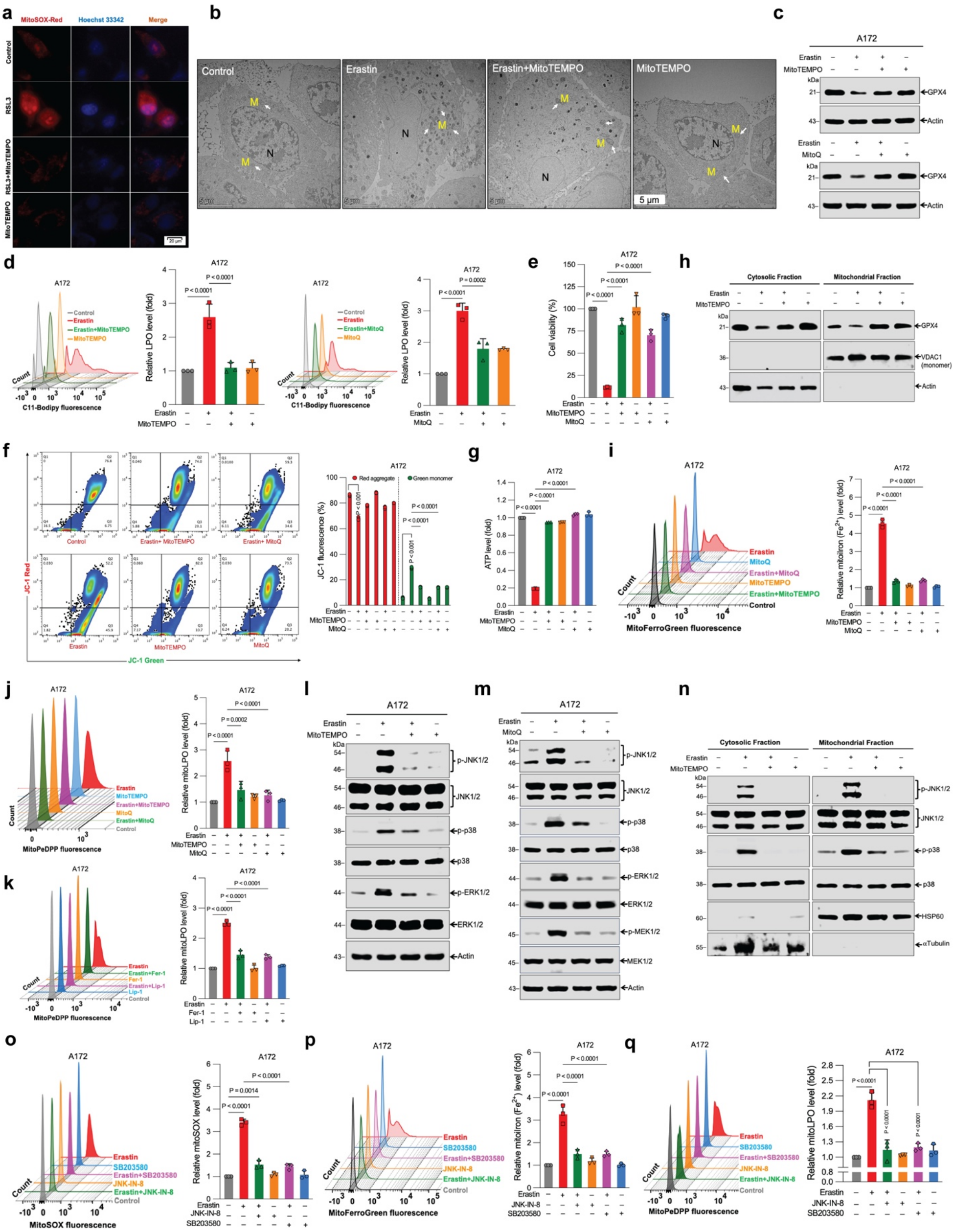
Mitochondrial ROS couple ferroptotic execution to mitochondrial MAPK activation. **a**-**k** *Contribution of mitochondrial ROS to ferroptotic execution.* GBM cells were pretreated with MitoTEMPO (10 µM) or MitoQ (2 µM), then treated with RSL3 (2 µM, 3 h) or erastin (10 µM, 24 h). **a** Mitochondrial superoxide detected with MitoSOX Red (red); nuclei counterstained with Hoechst 33342 (blue). Scale bar, 20 µm. **b** Mitochondrial ultrastructure by TEM in A172 cells; white arrowheads indicate shrunken mitochondria with ruptured outer membranes. Nucleus (N) and mitochondria (M) are outlined in black and yellow, respectively. Scale bar, 5 µm. **c** GPX4 immunoblot. **d** Lipid peroxidation by C11-BODIPY 581/591, as the oxidised:reduced ratio. **e** Cell viability (MTT assay). **f** Mitochondrial membrane potential by JC-1, as the aggregate:monomer ratio. **g** Intracellular ATP, as fold change relative to untreated control. **h** GPX4 immunoblot in cytosolic and mitochondrial fractions of erastin-treated cells with or without MitoTEMPO. **i** Mitochondrial Fe²⁺ by MitoFerroGreen in erastin-treated A172 cells with or without MitoTEMPO or MitoQ. **j**, **k** Mitochondrial lipid peroxidation by MitoPeDPP in erastin-treated cells pretreated with MitoTEMPO or MitoQ (**j**), or with Fer-1 (10 µM) or Lip-1 (1 µM) (**k**). **l**-**q** *Mitochondrial MAPK signaling and feedback to mitochondria.* **l**, **m** Immunoblot analysis of phosphorylated and total JNK, p38, ERK1/2 or MEK1/2 in A172 cells treated with erastin (10 µM, 24 h) in the presence or absence of MitoTEMPO (**l**) or MitoQ (**m**). **n** Immunoblot analysis of phosphorylated and total JNK and p38 in mitochondrial and cytosolic fractions of A172 cells treated with erastin (10 µM, 24 h) with or without MitoTEMPO. **o**-**q** A172 cells treated with erastin (10 µM, 24 h) with or without JNK-IN-8 (1 µM) or SB203580 (15 µM). **o** MitoSOX Red fluorescence. **p** Mitochondrial Fe²⁺ by MitoFerroGreen. **q** Mitochondrial lipid peroxidation by MitoPeDPP. Flow cytometry panels: representative plots (left), quantification (right). Fractionation purity was assessed with VDAC1 and actin (**i**) or HSP60 and α-tubulin (**o**); β-actin served as loading control for whole-cell blots. Blots represent three independent experiments; uncropped blots are shown in the Source Data file. Data are mean ± s.d. of *n* = 3 independent experiments; one-way ANOVA with Bonferroni’s post hoc test.

Ferroptosis is accompanied by characteristic mitochondrial morphology, including shrinkage, reduced cristae, and increased outer membrane density or rupture^1^. Transmission electron microscopy (TEM) of A172 cells showed that MitoTEMPO pretreatment attenuated erastin-induced mitochondrial shrinkage and cristae loss (Fig. 3b), linking mitoROS generation to these structural changes. To ask whether mitoROS production is functionally coupled to upstream ferroptotic signaling, we tested lipid peroxidation inhibitors and iron chelators; both blunted erastin- and RSL3-induced mitoROS accumulation (Supplementary Fig. 4e-g). Conversely, MitoTEMPO or MitoQ attenuated the full set of ferroptotic hallmarks we assessed: loss of GPX4, cellular probe oxidation, labile iron accumulation, lipid peroxidation, and erastin- and RSL3-induced cell death (Fig. 3c-e and Supplementary Fig. 4h-s). Mitochondrial oxidative stress, iron availability, and lipid peroxidation are therefore reciprocally coupled during ferroptotic execution. NADPH oxidases have been implicated in ferroptotic ROS production^41^, but neither diphenyleneiodonium (DPI) nor apocynin protected GBM cells (Supplementary Fig. 4t, u), indicating that NADPH oxidase activity is dispensable for ferroptosis in these cells.

Because mitoROS regulate mitochondrial function^42^, we asked whether ferroptotic stress compromised mitochondrial integrity. Erastin depolarized the mitochondrial membrane potential (Δψm), reducing JC-1 aggregate fluorescence and increasing monomer fluorescence, whereas MitoTEMPO and MitoQ preserved Δψm (Fig. 3f). Consistent with this, erastin reduced intracellular ATP, and both compounds attenuated this reduction (Fig. 3g). We then examined mitochondria-localized ferroptotic events. Subcellular fractionation showed that erastin reduced GPX4 in both cytosolic and mitochondrial fractions, with a more pronounced loss in the mitochondrial fraction, and MitoTEMPO attenuated the loss of mitochondrial GPX4 (Fig. 3h). Using the mitochondria-targeted probe MitoFerroGreen, we found that erastin increased mitochondrial Fe^2+^ levels, an effect blocked by MitoTEMPO and MitoQ (Fig. 3i). Because lipid peroxidation occurs across cytosolic and organellar membranes^43^, we assessed it specifically at mitochondria with MitoPeDPP: erastin induced accumulation of oxidized mitochondrial lipids, and MitoTEMPO and MitoQ abrogated this signal (Fig. 3j), as did lipophilic radical scavengers, iron chelators, and general antioxidants (Fig. 3k and Supplementary Fig. 4v-z). Together, these data place mitochondrial iron accumulation and lipid peroxidation downstream of mitoROS production and upstream of ferroptotic mitochondrial dysfunction.

### MitoROS and MAPK signaling form a feed-forward circuit at mitochondria

We next asked whether mitoROS drive the MAPK activation characterized above. MitoTEMPO or MitoQ attenuated erastin- and RSL3-induced phosphorylation of JNK, p38, ERK, and MEK (Fig. 3l, m, and Supplementary Fig. 4aa-ac), indicating that mitochondrial oxidative stress contributes to MAPK activation. Because activated MAPKs can translocate to mitochondria and act on organellar substrates, we next examined their distribution. Subcellular fractionation showed phosphorylated JNK and p38 in both cytosolic and mitochondrial fractions, with enrichment in the mitochondrial fraction after erastin treatment; MitoTEMPO pretreatment attenuated this enrichment (Fig. 3n), consistent with mitoROS-dependent recruitment or retention of activated JNK and p38 at mitochondria during ferroptotic stress.

If this mitochondrial pool is functionally consequential, inhibiting these kinases should reduce mitochondrial damage. Inhibition of JNK or p38 reduced erastin-induced mitoROS accumulation (Fig. 3o), mitochondrial Fe^2+^ overload (Fig. 3p), and mitochondrial lipid peroxidation (Fig. 3q), whereas ERK inhibition had a smaller though detectable effect (Supplementary Fig. 4ad). These results define a feed-forward circuit in which mitoROS promote MAPK activation, and mitochondrially localized JNK and p38 amplify mitochondrial oxidative stress, iron accumulation, and lipid peroxidation, coupling MAPK signaling to mitochondrial collapse during ferroptosis in GBM cells.

### VDAC1 oligomerization and cyclophilin D-sensitive permeability couple mitoROS to MAPK activation

VDAC1 regulates metabolite transport across the outer mitochondrial membrane, and its oligomerization has been linked to ferroptosis^14,26,31^. Erastin induced dose-dependent formation of VDAC1 oligomers, including dimers, trimers, and oligomers (Fig. 4a), and MitoQ reduced this oligomerization (Fig. 4b), placing VDAC1 assembly downstream of mitochondrial oxidative stress and consistent with reported links between VDAC1 oligomerization, iron homeostasis, mitoROS production, and ferroptotic death^26,44^.

**Fig. 4.**
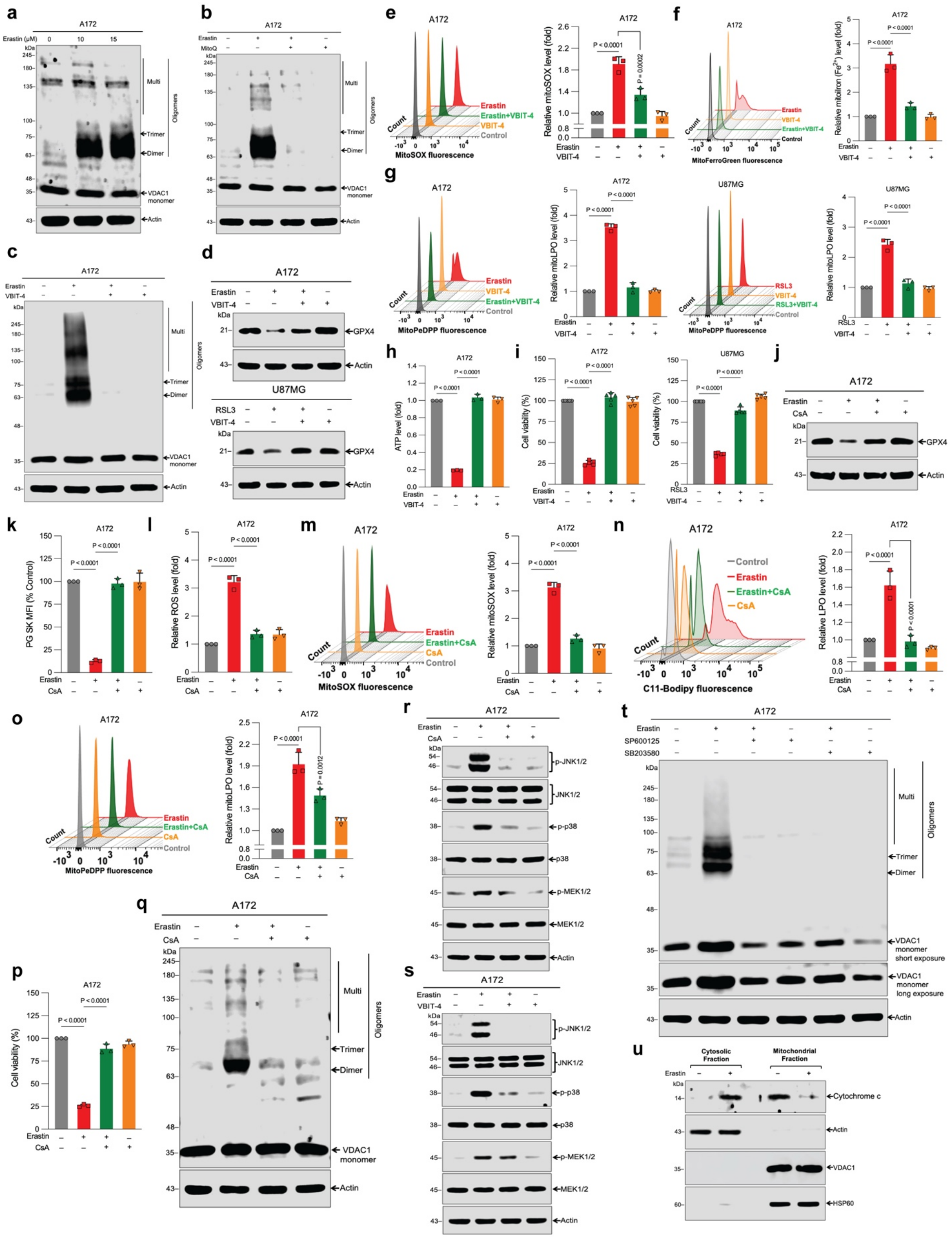
VDAC1 oligomerization and cyclophilin D-sensitive permeability couple mitochondrial ROS to MAPK activation. **a** Immunoblot analysis of VDAC1 oligomerization in A172 cells treated with the indicated concentrations of erastin (24 h) and cross-linked with EGS (500 µM, 15 min). Positions of VDAC1 monomers, dimers, trimers, and higher-order oligomers are indicated. **b** VDAC1 oligomerization in A172 cells treated with erastin (10 µM, 24 h) with or without MitoQ (2 µM). **c**-**i** A172 and U87MG cells pretreated with the VDAC1 oligomerization inhibitor VBIT-4 (10 µM), then treated with RSL3 (2 µM, 3 h) or erastin (10 µM, 24 h). **c** VDAC1 oligomerization. **d** GPX4 immunoblot. **e** Mitochondrial superoxide (MitoSOX Red). **f** Mitochondrial Fe²⁺ (MitoFerroGreen). **g** Mitochondrial lipid peroxidation (MitoPeDPP). **h** Intracellular ATP, as fold change relative to untreated control. **i** Cell viability (MTT assay). **j**-**p** A172 cells pretreated with CsA (10 µM), then treated with erastin (10 µM, 24 h). **j** GPX4 immunoblot. **k** Labile iron pool (PG SK), as a percentage of untreated control. **l** Cellular probe oxidation (DCFH-DA), as a percentage of untreated control. **m** Mitochondrial superoxide (MitoSOX Red). **n** Cellular lipid peroxidation (C11-BODIPY 581/591), as the oxidised:reduced ratio. **o** Mitochondrial lipid peroxidation (MitoPeDPP). **p** Cell viability (MTT assay). **q**-**s** A172 cells pretreated with CsA (10 µM) or VBIT-4 (10 µM), then treated with erastin (10 µM, 24 h). **q** VDAC1 oligomerization (CsA). **r**, **s** Immunoblot analysis of phosphorylated and total JNK, p38 and MEK1/2 in cells pretreated with CsA (**r**) or VBIT-4 (**s**). **t** VDAC1 oligomerization in A172 cells treated with erastin (10 µM, 24 h) with or without SP600125 (15 µM) or SB203580 (15µM), cross-linked with EGS as in **a**. **u** Immunoblot analysis of cytochrome c in mitochondrial and cytosolic fractions of A172 cells treated with erastin (10 µM, 24 h). Flow cytometry panels: representative plots (left), quantification (right). Fractionation purity was assessed with VDAC1, HSP60, and actin (**u**); β-actin served as a loading control for whole-cell blots. Blots represent three independent experiments; uncropped blots are shown in the Source Data file. Data are mean ± s.d. of *n* = 3 independent experiments; one-way ANOVA with Bonferroni’s post hoc test.

To test the functional requirement for VDAC1 oligomerization, we used VBIT-4, a selective inhibitor of VDAC1 oligomer formation. VBIT-4 pretreatment blocked erastin-induced oligomerization (Fig. 4c). In both erastin- and RSL3-treated cells, VBIT-4 preserved GPX4 abundance (Fig. 4d and Supplementary Fig. 5a) and limited mitochondrial ROS (Fig. 4e and Supplementary Fig. 5b, c), Fe²⁺ accumulation (Fig. 4f) and mitochondrial lipid peroxidation (Fig. 4g and Supplementary Fig. 5d), as well as cellular lipid peroxidation (Supplementary Fig. 5e), ATP loss (Fig. 4h) and cell death (Fig. 4i and Supplementary Fig. 5f). Effects on mitochondrial ROS and lipid peroxidation were reproduced with both inducers in A172 and U87MG cells. VDAC1 oligomerization is therefore required for ferroptosis induced by system Xc^−^ inhibition or GPX4 inactivation. Because VDAC1 oligomerization has been linked to mitochondrial permeability transition^45^, we asked whether cyclophilin D-dependent permeability contributes. Cyclosporin A (CsA), which inhibits cyclophilin D-dependent mPTP opening^46^, prevented the erastin-induced loss of GPX4, cellular and mitochondrial probe oxidation, labile iron loading, cellular and mitochondrial lipid peroxidation, and cell death (Fig. 4j-p). CsA also reduced erastin-induced VDAC1 oligomerization (Fig. 4q), indicating that VDAC1 assembly and cyclophilin D-sensitive permeability are mutually reinforcing rather than sequential.

We next asked whether these events link mitochondrial damage to MAPK activation. CsA attenuated erastin-induced phosphorylation of JNK, p38, and MEK (Fig. 4r), as did VBIT-4 for erastin- or RSL3-induced phosphorylation of the same kinases (Fig. 4s and Supplementary Fig. 5g, h). Conversely, JNK or p38 inhibition reduced erastin-induced VDAC1 oligomerization (Fig. 4t); JNK1 knockdown had the same effect, whereas JNK1 or p38 overexpression enhanced oligomer formation (Supplementary Fig. 5i-k). Consistent with a loss of outer membrane integrity, erastin-induced release of cytochrome c into the cytosol (Fig. 4u). Together, these results place VDAC1 oligomerization and cyclophilin D-sensitive permeability between mitoROS and MAPK activation, and show that JNK and p38 feedback to promote VDAC1 assembly, extending the feed-forward circuit described above to the mitochondrial membranes themselves.

### The mitoROS-MAPK axis drives autophagy-dependent ferroptosis

We previously showed that autophagy contributes to ferroptotic death^5,6^. Consistent with this, erastin induced time-dependent LC3-II accumulation and p62/SQSTM1 degradation in A172 cells (Supplementary Fig. 6a). Inhibition of lysosomal function with bafilomycin A1 (BafA1) or hydroxychloroquine (HCQ) protected cells from erastin-induced death (Supplementary Fig. 6b). Because static LC3-II and p62/SQSTM1 abundance cannot distinguish accelerated autophagosome biogenesis from impaired clearance, we assessed autophagic flux directly, comparing marker turnover with and without lysosomal inhibition. Both inhibitors further increased erastin-induced LC3-II accumulation and prevented p62/SQSTM1 loss (Fig. 5a); the magnitude of the BafA1-sensitive LC3-II pool was greater in erastin-treated than in control cells, indicating increased flux rather than impaired degradation. Autophagy blockade attenuated the loss of GPX4, labile iron accumulation, and lipid peroxidation (Fig. 5b-d). siRNA-mediated depletion of the autophagosome-formation gene ATG5^6^ (Supplementary Fig. 6c) reproduced these effects, suppressing LC3-II conversion and p62/SQSTM1 turnover, limiting GPX4 loss, and protecting cells from ferroptosis (Fig. 5e, f, and Supplementary Fig. 6d). Autophagic flux is therefore required for efficient ferroptotic execution in GBM cells.

**Fig. 5.**
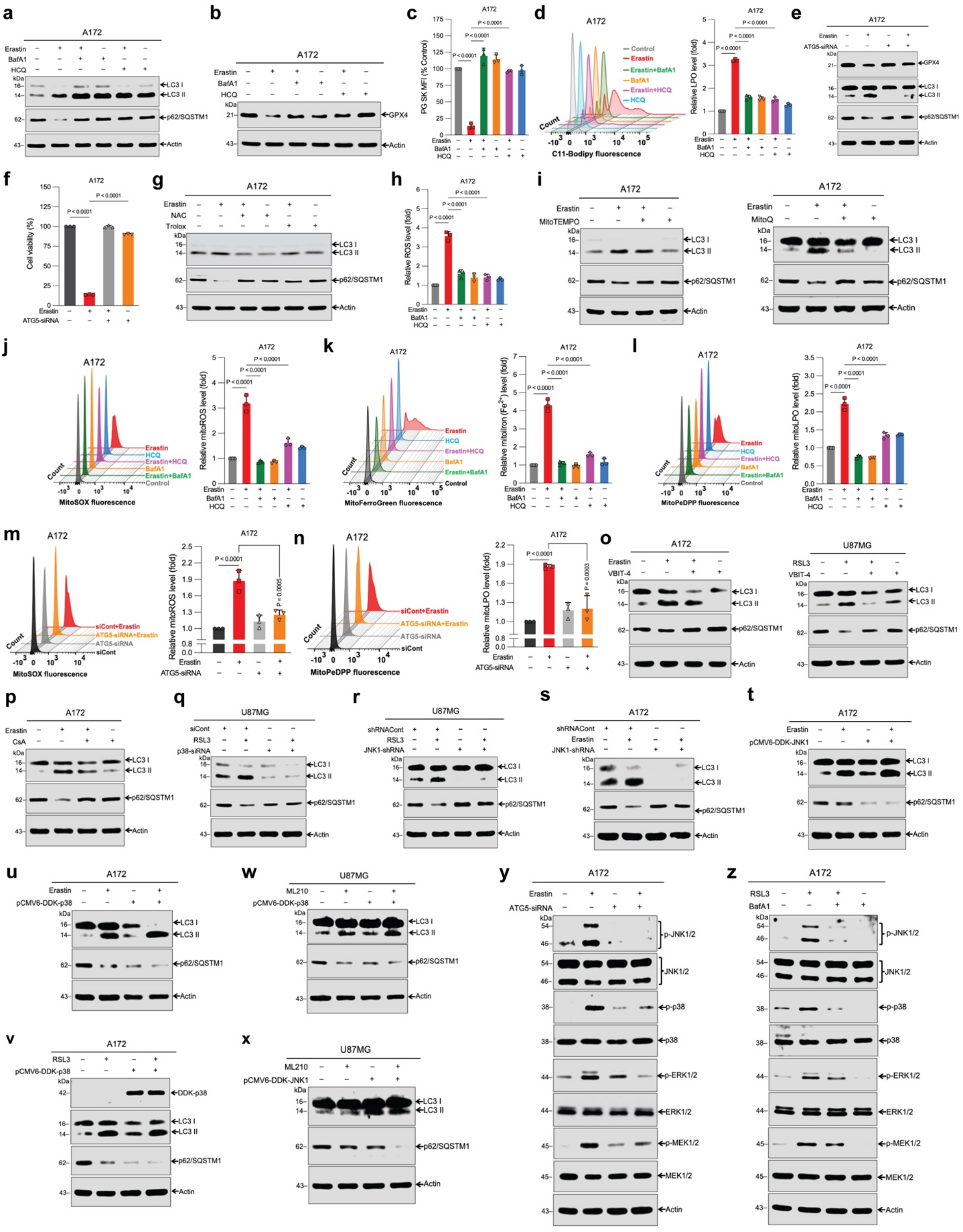
Reciprocal regulation of mitochondrial ROS, MAPK signaling and autophagy during ferroptosis. **a**-**d** GBM cells treated with erastin (10 µM, 24 h) with or without BafA1 (250 nM) or HCQ (5 µM). **a**, **b** Immunoblot analysis of LC3, p62/SQSTM1 (**a**) and GPX4 (**b**). **c** Labile iron pool (PG SK), as a percentage of untreated control. **d** Cellular lipid peroxidation (C11-BODIPY 581/591), as the oxidised:reduced ratio. **e**, **f** A172 cells transfected with *ATG5* siRNA or non-targeting control, then treated with erastin (10 µM, 24 h). **e** Immunoblot analysis of GPX4, LC3, and p62/SQSTM1. **f** Cell viability (MTT assay). **g** Immunoblot analysis of LC3 and p62/SQSTM1 in A172 cells pretreated with NAC (2.5 mM) or Trolox (1 mM), then treated with erastin (10 µM, 24 h). **h** Cellular probe oxidation (DCFH-DA) in cells treated as in **a**. **i** Immunoblot analysis of LC3 and p62/SQSTM1 in GBM cells pretreated with MitoTEMPO (10 µM) or MitoQ (2 µM), then treated with erastin (10 µM, 24 h). **j**-**n** GBM cells treated with erastin (10 µM, 24 h) with or without BafA1 (250 nM) or HCQ (5 µM) (**j**-**l**), or after *ATG5* siRNA transfection (**m**, **n**). **j**, **m** Mitochondrial superoxide (MitoSOX Red). **k** Mitochondrial Fe²⁺ (MitoFerroGreen). **l**, **n** Mitochondrial lipid peroxidation (MitoPeDPP). **o**, **p** Immunoblot analysis of LC3 and p62/SQSTM1 in A172 cells pretreated with VBIT-4 (10 µM) or CsA (10 µM), then treated with RSL3 (2 µM, 3 h) or erastin (10 µM, 24 h). **q**-**s** Immunoblot analysis of LC3 and p62/SQSTM1 in U87MG (**q**, **r**) or A172 (**s**) cells transfected with p38 siRNA or stably expressing shJNK1, then treated with RSL3 (2 µM, 3 h) or erastin (10 µM, 24 h). **t**-**x** Immunoblot analysis of LC3 and p62/SQSTM1 in cells transfected with pCMV6-DDK-JNK1 (**t**, **x**) or pCMV6-DDK-p38 (**u**-**w**), then treated with erastin (10 µM, 24 h) (**u**), RSL3 (2 µM, 3 h) (**v**), or ML210 (2.5 µM, 3 h) (**w**, **x**). **y**, **z** Immunoblot analysis of phosphorylated and total JNK, p38, ERK1/2, and MEK1/2 in cells treated with erastin (10 µM, 24 h) and transfected with *ATG5* siRNA (**y**) or with or without BafA1 (**z**). Flow cytometry panels: representative plots (left), quantification (right). β-actin served as a loading control. Blots represent three independent experiments; uncropped blots are shown in the Source Data file. Data are mean ± s.d. of *n* = 3 independent experiments; one-way ANOVA with Bonferroni’s post hoc test.

We next examined how oxidative stress and autophagy interact. NAC or Trolox attenuated erastin- and RSL3-induced LC3-II accumulation and p62/SQSTM1 degradation (Fig. 5g and Supplementary Fig. 6e), and BafA1 or HCQ reduced erastin-induced cellular probe oxidation (Fig. 5h). To ask whether this coupling is compartmentalized, we tested mitochondria-targeted antioxidants: MitoTEMPO and MitoQ suppressed ferroptosis-induced turnover of autophagic markers (Fig. 5i and Supplementary Fig. 6f), and conversely, HCQ, BafA1, and *ATG5* knockdown each reduced erastin-induced mitoROS accumulation, mitochondrial Fe²⁺ overload, and mitochondrial lipid peroxidation (Fig. 5j-n). Autophagic-lysosomal activity therefore contributes to mitochondrial oxidative and iron dysregulation during ferroptosis.

We considered whether this reflected selective mitochondrial turnover. Canonical mitophagy is orchestrated by PINK1/Parkin or by outer-membrane receptors such as BNIP3 and NIX^47^. Erastin reduced Parkin abundance without substantially altering NIX (Supplementary Fig. 6g), and inhibition of fission-dependent mitophagy with Mdivi-1 did not affect erastin-induced cell death (Supplementary Fig. 6h), pointing instead to a cargo-selective rather than bulk mitochondrial route. Because ROS accumulation and mPTP opening are established stimuli for macroautophagy^48^, we instead hypothesized that mitochondrial structural distress initiates the autophagic response. VBIT-4 or CsA suppressed erastin- and RSL3-induced LC3-II accumulation and preserved p62/SQSTM1 (Fig. 5o, p, and Supplementary Fig. 6i), placing VDAC1 oligomerization and cyclophilin D-sensitive permeability upstream of autophagy induction during ferroptotic stress.

MAPK signaling was likewise required. JNK inhibition with SP600125 reduced erastin-induced LC3-II accumulation and p62/SQSTM1 degradation (Supplementary Fig. 6j). p38 inhibition with either of two structurally unrelated compounds, SB203580 and SB239063, prevented p62 degradation; SB239063 also reduced LC3-II accumulation, whereas SB203580 did not, consistent with its reported p38-independent effects on autophagic flux^48^ (Supplementary Fig. 6k). siRNA-mediated p38 depletion and siRNA- or shRNA-mediated JNK1 knockdown had the same effect (Fig. 5q-s and Supplementary Fig. 2i-l, 6l). Conversely, JNK1 or p38 overexpression enhanced LC3-II accumulation and p62/SQSTM1 degradation in erastin-, RSL3-, or ML210-treated GBM cells, and also under basal conditions (Fig. 5t-x and Supplementary Fig. 2o, p). Autophagic-lysosomal activity in turn modulated MAPK activation: *ATG5* silencing, BafA1, or HCQ reduced ferroptosis-induced phosphorylation of JNK, p38, ERK, and MEK (Fig. 5y, z, and Supplementary Fig. 6m-o). These findings define a bidirectional mitoROS-MAPK-autophagy circuit that drives ferroptotic execution, and raise the question of which autophagic cargo supplies the iron for it.

### The mitoROS-MAPK signaling axis promotes ferroptosis through NCOA4-dependent ferritinophagy

We previously showed that NCOA4-mediated ferritinophagy promotes ferroptosis in GBM cells by driving ferritin degradation and iron release^6^. Here, erastin increased mitochondrial Fe^2+^ accumulation, detected as MitoFerroGreen fluorescence and quantified by flow cytometry; DFO abolished the signal (Fig. 6a, b), confirming that the probe reports chelatable Fe²⁺ accumulating in mitochondria during ferroptotic stress.

**Fig. 6.**
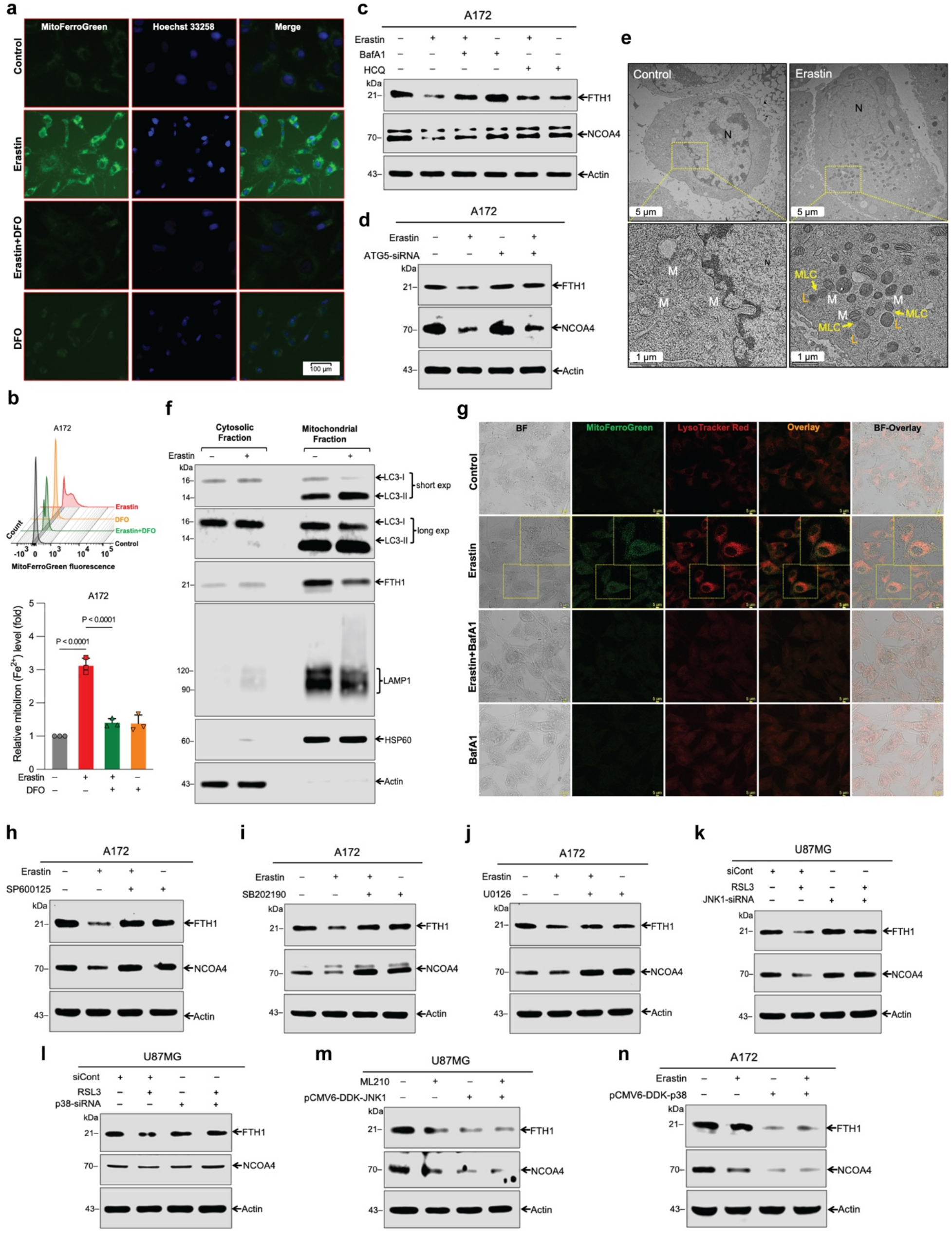
The mitoROS–MAPK axis promotes NCOA4-dependent ferritinophagy during ferroptosis. **a**, **b** GBM cells pretreated with DFO (100 µM), then treated with erastin (10 µM, 24 h). **a** Mitochondrial Fe²⁺ detected with MitoFerroGreen (green); nuclei counterstained with Hoechst 33342 (blue). Scale bar, 100 µm. **b** Mitochondrial Fe²⁺ by flow cytometry: representative plots (top), quantification (bottom). **c**, **d** Immunoblot analysis of FTH1 and NCOA4 in GBM cells treated with erastin (10 µM, 24 h) with or without BafA1 (250 nM) and HCQ (10 µM) (**c**) or after *ATG5* siRNA transfection (**d**). **e** Representative TEM images of A172 cells treated with erastin (10 µM, 24 h). Boxed regions are shown magnified. Nucleus (N), mitochondria (M), and lysosomes (L) are outlined in black, white, and orange, respectively, and yellow arrowheads indicate sites of mitochondria-lysosome (MLC) apposition. Scale bars, 5 µm (main) and 1 µm (insets). **f** Immunoblot analysis of LC3, FTH1, and LAMP1 in mitochondrial and cytosolic fractions of A172 cells treated with erastin (10 µM, 24 h). HSP60 and actin served as mitochondrial and cytoplasmic loading controls, respectively. **g** Confocal imaging of A172 cells pretreated with BafA1 (250 nM), then treated with erastin (10 µM, 24 h), showing MitoFerroGreen (green) and LysoTracker Deep Red (red). Boxed regions are shown magnified. Scale bars: 5 µm (main) and 2 µm (insets). **h**-**j** Immunoblot analysis of FTH1 and NCOA4 in A172 cells treated with erastin (10 µM, 24 h) with or without SP600125 (JNK, 15 µM), SB202190 (p38, 20 µM), or U0126 (MEK1/2, 15 µM). **k**, **l** Immunoblot analysis of FTH1 and NCOA4 in U87MG cells transfected with siRNA targeting JNK1 (**j**) or p38 (**k**), then treated with RSL3 (2 µM, 3 h). **m**, **n** Immunoblot analysis of FTH1 and NCOA4 in cells transfected with pCMV6-DDK-JNK1 (**m**) or pCMV6-DDK-p38 (**n**), then treated with ML210 (2.5 µM, 3 h) or erastin (10 µM, 24 h). Images were acquired with identical excitation and emission settings. β-actin served as a loading control for whole-cell blots. Blots represent three independent experiments; uncropped blots are shown in the Source Data file. Data are mean ± s.d. of *n* = 3 independent experiments; one-way ANOVA with Bonferroni’s post hoc test.

Because ferritinophagy is the major selective autophagy pathway controlling ferroptotic iron availability^4^, we asked whether ferritin turnover here depends on autophagic flux. Lysosomal inhibition with BafA1 or HCQ, and *ATG5* silencing, each attenuated erastin- and RSL3-induced degradation of FTH1 and NCOA4 (Fig. 6c, d), consistent with autophagic-lysosomal turnover of both proteins. Scavenging ROS with NAC or Trolox reduced erastin-induced FTH1 and NCOA4 degradation (Supplementary Fig. 7a), and MitoTEMPO and MitoQ suppressed ferritin degradation induced by erastin or RSL3 (Supplementary Fig. 7b-d), linking mitochondrial oxidative stress to ferritinophagy; consistent with this ordering, the same compounds prevented mitochondrial Fe²⁺ accumulation (Fig. 3j). Inhibiting VDAC1 oligomerization with VBIT-4 or cyclophilin D-dependent permeability with CsA likewise attenuated the erastin- and RSL3-induced loss of FTH1 and NCOA4 (Supplementary Fig. 7e-h). Thus, these findings support an association between mitochondrial stress, VDAC1 oligomerization, and cyclophilin D-sensitive permeability, and suggest that each is required for efficient ferritinophagy during ferroptosis.

We next asked whether mitochondria-lysosome contact sites (MLCs) participate in this process^35^. We first examined mitochondria-lysosome proximity at the ultrastructural level by TEM. In erastin-treated A172 cells, condensed mitochondria were frequently observed in close apposition to lysosome-like structures, which were less frequently seen in untreated controls (Fig. 6e). Subcellular fractionation showed that erastin increased LC3-II and reduced FTH1 abundance in the crude mitochondrial (heavy-membrane) fraction (Fig. 6f), consistent with increased association between mitochondria and the autophagic machinery. This fraction was enriched for HSP60 and devoid of actin, confirming separation from the cytosol, and contained the lysosomal membrane protein LAMP1^50^ in both control and erastin-treated cells, indicating that lysosomes co-sediment with mitochondria under these conditions. To further assess this spatial relationship, we co-stained A172 cells with MitoFerroGreen and LysoTracker Red to visualize mitochondrial Fe²⁺ and lysosomes during ferroptosis. Erastin markedly increased both mitochondrial Fe²⁺ accumulation and the spatial overlap between the two signals, seen as yellow-orange puncta in the merged images (Fig. 6g). BafA1 prevented the erastin-induced increase in mitochondrial Fe²⁺ (Fig. 6g), indicating that lysosomal function is required for mitochondrial iron accumulation; because BafA1 also abolishes LysoTracker staining, its effect on signal overlap cannot be interpreted independently. Together, these data support increased mitochondria-lysosome proximity during ferroptosis and suggest that this spatial association may facilitate ferritin turnover and mitochondrial iron accumulation.

Finally, we examined whether MAPK signaling governs ferritinophagy. Inhibition of JNK, p38, or MEK-ERK suppressed erastin-, RSL3-, and ML210-induced degradation of FTH1 and NCOA4 (Fig. 6h-j and Supplementary Fig. 2a-c). Corroborating this, genetic silencing of JNK or p38 similarly preserved FTH1 and NCOA4 abundance during ferroptosis (Fig. 6k, l, and Supplementary Fig. 2i-l, 7i, j). Conversely, JNK1 or p38 overexpression accelerated FTH1 and NCOA4 turnover under basal and ferroptotic conditions and sensitized GBM cells to death (Fig. 6m, n, and Supplementary Fig. 2o, p, r, 7k, l). Together, these results place NCOA4-mediated ferritinophagy as a downstream effector of the mitoROS-VDAC1-mPTP-MAPK axis, linking mitochondrial stress to iron mobilization, lipid peroxidation, and ferroptotic death in GBM cells.

### MitoROS scavenging attenuates IKE-induced tumor suppression *in vivo*

Imidazole ketone erastin (IKE) is a potent, metabolically stable erastin analog suitable for *in vivo* studies^51^. We first characterized its activity in A172 cells. IKE-induced cell death was rescued by radical-trapping antioxidants (Fer-1, Lip-1), iron chelation (DFO), general antioxidants (NAC, GSH, Tiron, Trolox), mitochondrial antioxidants (MitoTEMPO, MitoQ), lysosomal inhibition (BafA1), VBIT, CsA, and inhibitors of JNK, p38, or MEK-ERK (SP600125, SB203580, U0126) (Fig. 7a), recapitulating the full set of dependencies defined above with erastin and RSL3. MitoTEMPO prevented IKE-induced increases in mitoROS, mitochondrial labile iron, and mitochondrial lipid peroxidation (Fig. 7b-d), and reversed IKE-induced phosphorylation of JNK, p38, ERK, and MEK1/2, preserved GPX4 abundance, and prevented LC3-II accumulation and degradation of p62/SQSTM1 and FTH1 (Fig. 7e, f). By contrast, the pan-caspase inhibitor z-VAD-FMK did not protect against IKE-induced death (Fig. 7a) or alter PARP cleavage under mitoROS inhibition (Fig. 7f), consistent with a caspase-independent mechanism. Together with the protection conferred by MitoTEMPO, these data indicate that mitochondrial oxidative stress is required for IKE-induced ferroptosis.

**Fig. 7.**
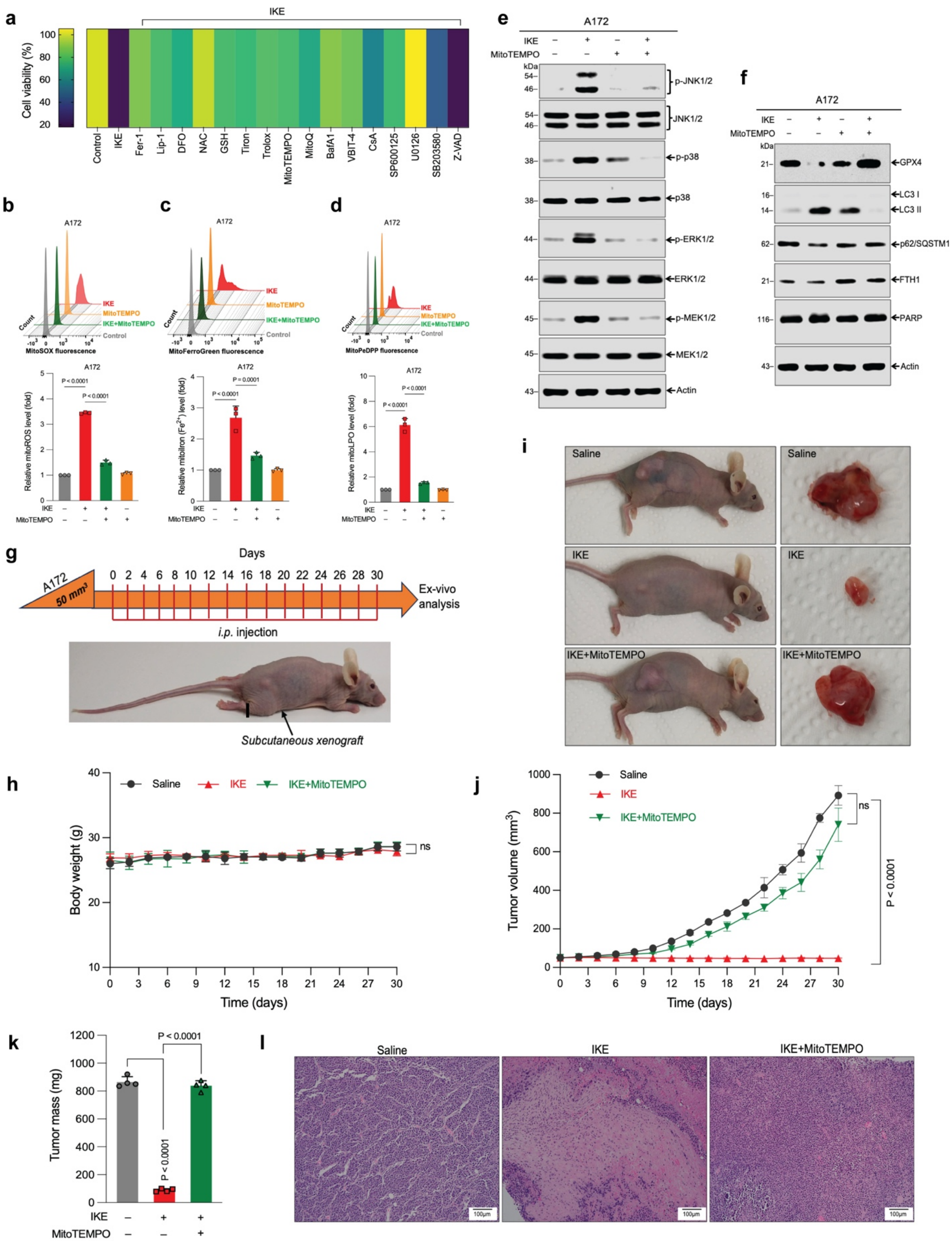
MitoROS scavenging attenuates IKE-induced tumor suppression in vivo. **a** Cell viability of A172 cells treated with IKE (10 µM, 24 h) following pretreatment with Fer-1, Lip-1, DFO, NAC, GSH, Tiron, Trolox, MitoTEMPO, MitoQ, BafA1, VBIT-4, CsA, SP600125, U0126, SB203580, or Z-VAD-FMK. Concentrations are listed in the Methods. **b**-**f** A172 cells treated with IKE (10 µM, 24 h) with or without MitoTEMPO (10 µM). **b** Mitochondrial superoxide (MitoSOX Red). **c** Mitochondrial Fe²⁺ (Mito-FerroGreen). **d** Mitochondrial lipid peroxidation (MitoPeDPP). **e** Immunoblot analysis of phosphorylated and total JNK, p38, ERK1/2, and MEK1/2. **f** Immunoblot analysis of GPX4, LC3, p62/SQSTM1, FTH1 and PARP. **g** Schematic of the *in vivo* experimental design. A172 cells were implanted subcutaneously into female BALB/c nude mice (8 weeks old, 25.5 ± 1.3 g). When tumors reached approximately 50 mm³, mice were randomized into three groups (*n* = 4 per group) and given intraperitoneal injections (i.p.) of saline, IKE (23 mg kg⁻¹), or IKE plus MitoTEMPO (0.7 mg kg⁻¹), once every two days for 30 days. Tumor volume and body weight were monitored throughout, and tumors were harvested at endpoint. **h** Body weight over the 30-day treatment period. **i** Representative photographs of tumor-bearing mice at endpoint (left) and of excised tumors (right). **j** Tumor volume, calculated as described in Methods. **k** Tumor mass on day 30. **l** Hematoxylin and eosin staining of xenograft sections at day 30; images are representative of four mice per group. Scale bar, 100 µm *In vitro*: β-actin served as a loading control; blots represent three independent experiments, with uncropped images in the Source Data file. Data are mean ± s.d. of *n* = 3 independent experiments; one-way ANOVA with Bonferroni’s post hoc test. *In vivo*: data are mean ± s.d. of *n* = 4 mice per group; one-way ANOVA with Tukey’s post hoc multiple-comparison test.

To test whether mitoROS contribute to the antitumor activity of IKE *in vivo*, mice bearing A172 xenografts were treated once tumors reached ∼50 mm³ (n = 4 per group) with intraperitoneal saline (0.02% DMSO), IKE (23 mg/kg), or IKE (23 mg/kg) plus MitoTEMPO (0.7 mg/kg). Fifteen doses were given every two days over 30 days (Fig. 7g). Body weight did not differ between groups (Fig. 7h). After 30 days, IKE suppressed tumor growth, with a mean tumor volume of 48.2 ± 2.8 mm³ compared with 892.3 ± 51.1 mm³ in saline-treated controls, a 94.6% reduction. Co-administration of MitoTEMPO attenuated this effect (740.1 ± 86.9 mm³; Fig. 7j). Excised tumors (Fig. 7i) and final tumor mass (Fig. 7k) showed the same pattern: 88.7 ± 10.8 mg with IKE, versus 865.2 ± 37.5 mg with saline and 837.2 ± 37.5 mg with IKE plus MitoTEMPO, or 9.8- and 9.4-fold heavier than IKE alone. Hematoxylin and eosin (H&E) staining showed extensive tumor-cell damage in the IKE group that was less pronounced in the saline and co-treatment groups (Fig. 7l). Histopathological examination revealed no overt abnormalities in heart, kidney, liver, lung, or spleen in any group (Supplementary Fig. 8). Collectively, these findings indicate that mitochondrial oxidative stress contributes to the antitumor efficacy of IKE in this model, consistent with the mitoROS dependence defined *in vitro*.

## Discussion

We define here a mitoROS-VDAC1-mPTP-MAPK signaling axis that links mitochondrial stress to ferritinophagy-dependent ferroptosis in GBM cells. Ferroptotic stimuli raised mitoROS, promoted VDAC1 oligomerization and cyclophilin D-sensitive permeability transition, activated mitochondrial MAPK signaling, and drove NCOA4-dependent ferritin degradation; disrupting any of these steps limited mitochondrial iron accumulation, lipid peroxidation, and death. These results position mitochondria not merely as targets of oxidative injury but as organizers of the kinase signaling, autophagic flux, and iron mobilization that execute ferroptosis^25,52,53^.

The principal conceptual advance is the localization of MAPK signaling to mitochondria during ferroptotic execution. MAPK involvement in ferroptosis is established through both the RAS-RAF-MEK-ERK cascade and stress-responsive ASK1-p38 and JNK signaling^1,14–16,54^, but has generally been treated as a diffuse cytosolic stress response. We find instead that activated JNK and p38 accumulate on mitochondria in a mitoROS-dependent manner, coincident with mitochondrial lipid peroxidation, and that inhibiting these kinases reduces mitoROS, mitochondrial Fe²⁺, and mitochondrial lipid peroxidation. The relationship is therefore reciprocal: MAPK activation requires iron and lipid peroxidation, yet MAPK activity is also required for their full accumulation.

VDAC1 oligomerization and cyclophilin D-sensitive permeability transition provide a plausible mechanism for this coupling^14,31,44,55–57^. Erastin induced higher-order VDAC1 assemblies that mitochondria-targeted antioxidants prevented, and blocking either VDAC1 oligomerization or cyclophilin D-dependent permeability transition preserved mitochondrial membrane potential, limited ferroptotic signaling, and reduced JNK, p38, and MEK phosphorylation, placing these membrane events upstream of kinase activation. This bears on a continuing disagreement about how far mitochondria contribute to ferroptosis: mitochondrial function is required for ferroptosis induced by cysteine deprivation but reportedly dispensable when GPX4 is inhibited directly^29^. Our data argue that mitochondria are required under both conditions in GBM cells, since RSL3 and ML210 engaged the same mitochondrial circuit as erastin.

Autophagy shapes ferroptotic sensitivity^4–6^, but the cargo-selective route has been unclear. Blocking autophagosome formation or lysosomal function limited GPX4 loss, iron accumulation, lipid peroxidation, and death, and these effects tracked with preservation of FTH1 and NCOA4 rather than with mitochondrial clearance: inhibiting fission-dependent mitophagy did not protect, and Parkin and NIX abundance did not indicate canonical mitophagy. Ferritin turnover, not bulk mitochondrial degradation, therefore appears to be the operative pathway. Ultrastructural analysis supported this interpretation: erastin-treated cells contained condensed mitochondria in close apposition to lysosome-like structures, which were less frequent in untreated controls. Increased LC3-II in the crude mitochondrial fraction, together with greater overlap between mitochondrial Fe²⁺ and lysosomal signals and the loss of mitochondrial iron accumulation under BafA1, is consistent with ferritin degradation and iron release occurring near mitochondria, where newly liberated Fe²⁺ would be well positioned to amplify local peroxidation. This proximity may facilitate ferritin delivery to lysosomes and mitochondrial iron uptake, but testing this will require disruption of mitochondria-lysosome tethering. How iron crosses into the matrix is likewise unresolved: mitoferrin-mediated import and the BDH2-dependent lysosome-to-mitochondrion transfer described at mitochondria-lysosome contacts^33^ are both plausible, and discriminating between them is an obvious next step.

The therapeutic reading of these findings requires care. Every intervention that disrupted the axis scavenging mitoROS, blocking VDAC1 oligomerization or permeability transition, inhibiting MAPK signaling, or preventing ferritinophagy protected GBM cells, and MitoTEMPO correspondingly blunted the antitumor activity of IKE *in vivo*. The implication is that this circuit should be engaged rather than inhibited when the goal is tumor cell death, and that its components may serve as markers of ferroptotic responsiveness. This raises a caution for clinical practice: MEK and p38 inhibitors are in use or in trials as anticancer agents, and our data predict they would confer ferroptosis resistance in glioma, a prediction that warrants direct testing before combining MAPK-directed drugs with ferroptosis inducers. Conversely, the same nodes may offer handles for limiting ferroptotic injury in non-malignant tissue.

Several limitations qualify these conclusions. Our functional analyses rely substantially on pharmacological inhibitors; although we used structurally unrelated compounds against key nodes and corroborated the JNK, p38, and autophagy arms genetically, we acknowledge that cyclosporin A inhibits calcineurin in addition to cyclophilin D, so the permeability transition results require genetic confirmation. Similarly, SB203580 inhibits PIKfyve and induces autophagy independently of p38^58^, which likely explains why it did not reduce LC3-II; p62 turnover, reduced by both p38 inhibitors, is the more interpretable flux readout in this setting. Because interventions that prevent death also preserve the markers that report it, causal ordering within the circuit rests on kinetic rather than purely pharmacological evidence. Further, our evidence for mitochondria-lysosome association is spatial rather than structural: TEM and confocal imaging report apposition, not the 10-30 nm separation that defines a contact site, and the crude mitochondrial fraction co-sediments lysosomes. The contribution of contact sites to ferritin turnover therefore remains provisional, and will require high-resolution or correlative imaging together with manipulation of tethering machinery. Finally, our *in vivo* analysis used a subcutaneous xenograft in established GBM lines; an orthotopic intracranial model and patient-derived cells will be required to assess blood-brain barrier penetration and the contribution of the brain microenvironment to ferroptotic sensitivity.

In summary, we identify a self-reinforcing mitochondrial circuit that drives ferritinophagy-dependent ferroptosis in GBM cells. By connecting mitoROS production, VDAC1 oligomerization, permeability transition, mitochondrially localized MAPK signaling, and NCOA4-mediated ferritin turnover (Fig. 8), this work offers a mechanistic account of how mitochondrial membrane stress is converted into iron-dependent lipid peroxidation, and identifies nodes at which ferroptotic vulnerability might be tuned.

**Fig. 8.**
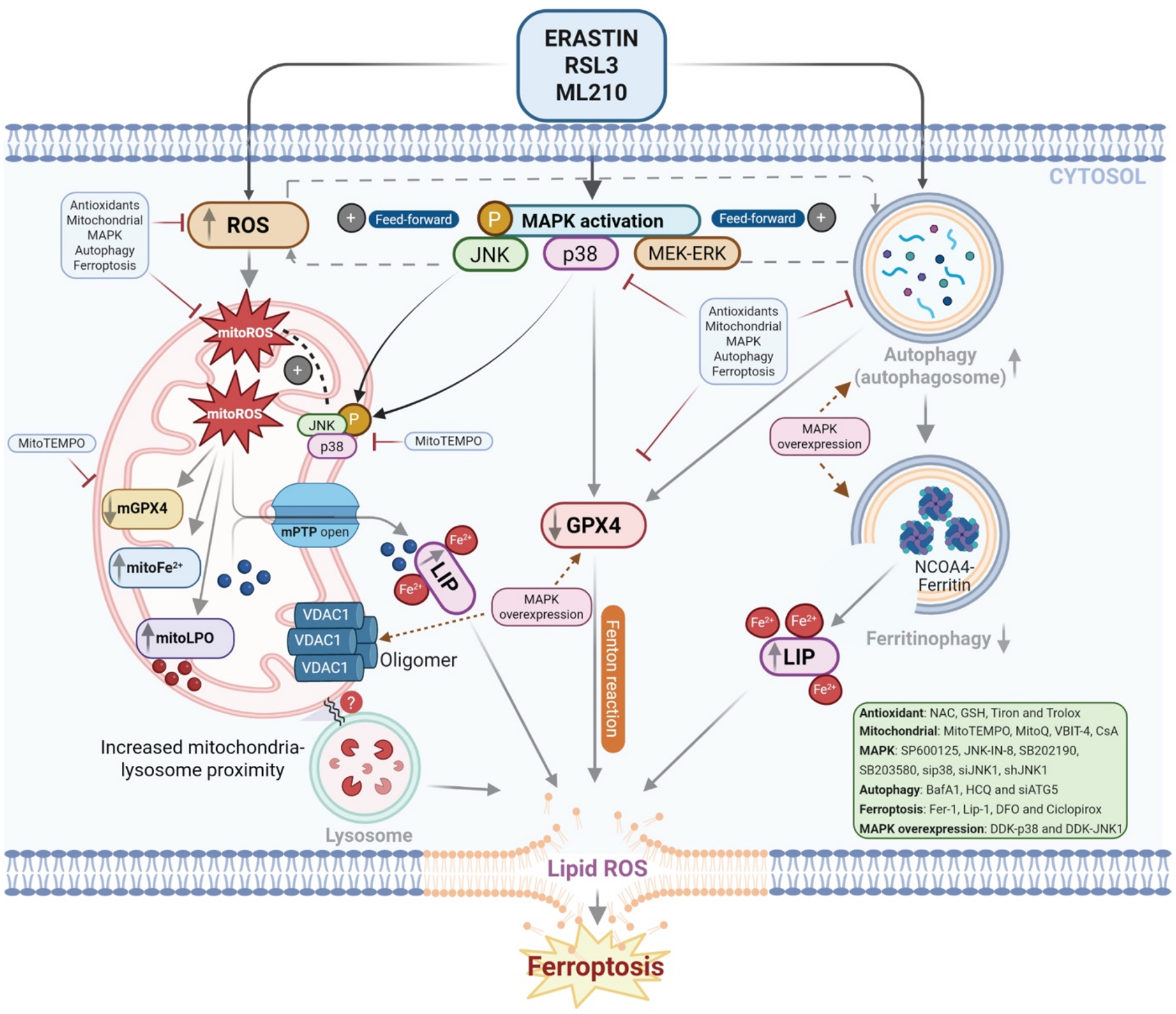
Proposed model: a mitoROS-VDAC1-mPTP-MAPK circuit drives ferritinophagy-dependent ferroptosis in glioblastoma. Ferroptotic stimuli (Erastin, RSL3, ML210) trigger accumulation of mitochondrial ROS (mitoROS), which promotes VDAC1 oligomerization and cyclophilin D-sensitive opening of the mitochondrial permeability transition pore (mPTP), disrupting mitochondrial homeostasis and activating JNK, p38, and MEK-ERK signaling. Activated JNK and p38 are recruited to, or retained at, mitochondria, where they reinforce mitoROS production, a feed-forward loop that amplifies mitochondrial dysfunction, Fe²⁺ accumulation, and lipid peroxidation. In parallel, MAPK signaling promotes autophagic flux and NCOA4-dependent ferritinophagy, degrading ferritin and releasing redox-active iron into the labile iron pool, while loss of GPX4 limits detoxification of lipid hydroperoxides. Ferritin degradation is proposed to occur near mitochondria: increased mitochondria-lysosome apposition was observed during ferroptotic stress, although membrane contact was not resolved at the relevant scale. Convergence of mitoROS, labile iron accumulation, and impaired GPX4-dependent defense drives membrane lipid peroxidation and ferroptosis in glioblastoma cells. Solid arrows denote relationships supported by data in this study. The pharmacological inhibitors and genetic tools used to interrogate each node are listed in the box.

## Methods

### Reagents and antibodies

Erastin (#E7781), (1S, 3R)-RSL3 (#SML2234), MTT (3-[4,5-dimethylthiazol-2-yl]-2,5-diphenyl tetrazolium bromide; #M5655), sodium chloride (#S3014), GSH (#G3664), NAC (#A9165), Tiron (1,2-dihydroxybenzene-3,5-disulfonate; #89460), Trolox (6-Hydroxy-2,5,7,8-tetramethylchromane, #238813), Bisbenzimide (Hoechst 33258; #B2883), Lip-1 (#SML1414), HCQ (#H0915), dimethyl sulfoxide (DMSO; #5879, #D4259), Diphenyleneiodonium chloride (#D2926), DCFH-DA (#D6883), phenylmethylsulfonyl fluoride (PMSF; #P7626), Trypan blue 0.4% (#T-8154), dithiothreitol (DTT; #D9779), and 37% formaldehyde (#F-1268) were purchased from Sigma Chemical Co. (St. Louis, MO, USA). Erastin (#S7242), Adezmapimod (SB203580, #S1076), SB239063 (#S7741), Trametinib (GSK1120212, #S2673), JNK-IN-8 (#S4901), Mitoquinone mesylate (#S8978), Mdivi-1 (#S7162), VBIT-4 (#S3544), and ML210 (#S0788) were purchased from Selleck Chemicals LLC (Houston, USA). Cyclopirox (#16021) was purchased from Cayman Chemical Company (Michigan, USA). U0126 (#SC-222395A), SB202190 (#SC-202334), Cyclosporin A (#SC-3503), MitoTEMPO (#SC-221945), Apocynin (#178385), SP600125 (#SC-200635), Fer-1 (#SC-498126), DFO (#SC-203331), and BafA1 (#SC-201550) were purchased from Santa Cruz Biotechnology (Dallas, CA, USA). Imidazole ketone erastin (IKE) (#HY-114481) was purchased from MedChemExpress LLC (New Jersey, USA). Pierce BCA Protein Assay Kit (#23225) was purchased from Thermo Fisher Scientific (Grand Island, NY). Pierce BCA Protein Assay Kit (#23225; Thermo Fisher, CA, USA). Necrosulfonamide (NSA; #490073) and GSKʹ872 (#530389) were purchased from Calbiochem (San Diego, CA, USA). GSKʹ963 (#GLXC-08006) was purchased from Glixx Laboratories, Hopkinton, MA, USA. N-benzoyloxycarbonyl-Val-Ala-Asp fluoro-methyl ketone (z-VAD-FMK; #ALX260-020-M005) was purchased from Enzo Life Sciences, Switzerland. MegaTran 1.0 (#TT200002) was purchased from Origene Technologies (Rockville, MD, USA). HiPerFect transfection reagent (#301705) was purchased from Qiagen (Valencia, CA, USA). Puromycin (#ANT-PR-1) was purchased from InvivoGen (San Diego, CA, USA). Dulbecco’s modified essential medium (DMEM; #31885), phosphate-buffered saline (PBS; #14190-094), trypsin-EDTA (#25300-054), penicillin-streptomycin (#15140-122), and fetal bovine serum (FBS; #10270) were purchased from Gibco BRL (Grand Island, NY, USA).

### Cell culture conditions and drug treatment

The human glioblastoma cell line U87MG (ATCC, Manassas, VA, USA; cat. no. HTB-14, RRID: CVCL_0022) and A172 (European Collection of Authenticated Cell Cultures, Porton Down, Salisbury, UK; cat. no. 88062428, RRID: CVCL_0131) were maintained in DMEM. All cells were supplemented with 10% heat-inactivated fetal bovine serum, 50 IU mL⁻¹ penicillin, and 50 µg mL⁻¹ streptomycin, in a humidified atmosphere of 5% CO_2_ in air at 37 °C. Cultures were tested for mycoplasma every three months using the MycoAlert™ Mycoplasma Detection Kit (#LT07-118; Lonza, Basel, Switzerland) and were consistently negative.

### Reagents and treatments

Cells were grown to about 70-80% confluence and then treated with specified drugs at required concentrations and for different time periods. Ferroptosis was induced with erastin (10 µM, 24 h), RSL3 (2 µM, 3 h), ML210 (2.5 µM, 3 h), or imidazole ketone erastin (IKE; 10 µM, 24 h). Where indicated, cells were pretreated for 1 h before induction with the radical-trapping antioxidants Fer-1 (10 µM) or Lip-1 (1 µM); the iron chelators DFO (100 µM) or Ciclopirox (10 µM); the antioxidants NAC (2.5 mM), GSH (2.5 mM), Trolox (1 mM) or Tiron (1 mM); or the mitochondria-targeted antioxidants MitoTEMPO (10 µM) or MitoQ (2 µM in A172 and 1 µM in U87MG cells, optimized for each line). MAPK signaling was inhibited with SP600125 (JNK, 15 µM), JNK-IN-8 (JNK1/2/3, 1 µM), SB202190 (p38, 20 µM), SB203580 (p38, 15 µM), SB239063 (p38, 15 µM), U0126 (MEK1/2, 15 µM), trametinib (MEK1/2, (50 nM) or NQDI-1 (ASK1, 1 µM). Mitochondrial membrane remodeling was blocked with the VDAC1 oligomerization inhibitor VBIT-4 (10 µM) or the cyclophilin D inhibitor cyclosporin A (10 µM). Autophagic and lysosomal function was inhibited with BafA1 (250 nM) or HCQ (5 µM), and fission-dependent mitophagy with Mdivi-1 (5 µM). NADPH oxidases were inhibited with apocynin (50 µM) or diphenyleneiodonium (0.5 µM), applied 1 h before induction, and caspases were inhibited with Z-VAD-FMK (50 µM). For VDAC1 oligomerization analysis, cells were cross-linked with ethylene glycol bis(succinimidyl succinate) (EGS; 500 µM, 15 min) before lysis. All compounds were dissolved in DMSO unless otherwise stated, with a final vehicle concentration of 0.05% in all conditions including controls; vehicle-treated cells served as controls throughout.

### Viability assays

Cell viability was assessed by MTT reduction as described previously^6^. Cells were seeded in 96-well flat-bottom plates in 100 μL medium at 8,000 cells per well for RSL3 experiments and 5,000 cells per well for erastin experiments, and allowed to attach for 24 h before treatment. After treatment for the indicated times, 25 μL of MTT (5 mg mL⁻¹ in PBS) was added to each well, and plates were incubated for a further 2 h at 37 °C. After the incubation, the formazan crystals were solubilized in 200 μL of DMSO, and the absorbance at 570 nm was measured using an EnSpire™ multimode plate reader (PerkinElmer, Waltham, MA, USA). Viability is expressed as a percentage of the untreated control.

### Intracellular ATP measurement

Intracellular ATP was quantified using the CellTiter-Glo^®^ 2.0 cell viability kit (#G9241; Promega, Madison, WI, USA) according to the manufacturer’s instructions. Cells were seeded at 5,000 cells per well in 100 µL medium in opaque-walled 96-well plates 24 h before treatment. After the indicated treatments, plates and reagents were equilibrated to room temperature for 30 min, 100 µL of CellTiter-Glo^®^ 2.0 reagent was added to each well, and plates were mixed for 2 min on an orbital shaker to induce lysis, then incubated for 10 min at room temperature to stabilize the luminescent signal. Luminescence was measured on an EnSpire™ multimode plate reader (PerkinElmer, Waltham, MA, USA). ATP content is expressed as fold change relative to the untreated control and was normalized to cell number.

### Preparation of protein lysate and immunoblot analysis

Cells were lysed in ice-cold RIPA lysis buffer (50 mM Tris-HCl, pH 7.4, 1% NP-40, 40 mM NaF, 150 mM NaCl, 10 mM Na_3_VO_4_, 1 mM PMSF, 10 mM DTT), supplemented with an EDTA-free protease inhibitor cocktail tablet. Whole-cell lysates were centrifuged, and protein concentration was quantified with the Pierce™ BCA Protein Assay Kit (#23225; Thermo Fisher Scientific, Rockford, IL, USA). Lysates were mixed with 6X loading buffer and boiled at 100 °C for 5 min. Equal amounts of protein were resolved on 10-15% SDS-PAGE gels, and the acrylamide percentage was chosen according to the molecular weight of the target. Proteins were transferred to a nitrocellulose membrane by the wet transfer method using a Bio-Rad electrotransfer apparatus (Bio-Rad, Hercules, CA, USA). Membranes were blocked for 1 h at room temperature in 5% (w/v) non-fat dried milk in Tris-buffered saline containing 0.1% Tween-20 (TBST); phosphorylation-specific antibodies were blocked and diluted in 5% (w/v) non-fat dried milk in TBST. Membranes were then incubated with primary antibodies overnight at 4 °C, washed three times in TBST, and incubated with horseradish peroxidase-conjugated secondary antibodies (Jackson ImmunoResearch, UK) for 2 h at 37 °C, followed by three further washes. Antibody sources, catalog numbers, and working dilutions are listed in Supplementary Table 1a. Protein signals were developed using SuperSignal™ West Pico Plus (#34580) or SuperSignal™ West Femto maximum sensitivity chemiluminescence substrate (#34095; both Thermo Fisher Scientific, Rockford, IL, USA), and blots were captured using the GeneGnome Imaging System (Syngene, MD, USA). Uncropped scans of all blots are provided in the Source Data file.

### Subcellular fractionation

Cytosolic and mitochondrial fractions were isolated using a commercial kit according to the manufacturer’s instructions. Briefly, cells were harvested and resuspended in ice-cold mitochondrial isolation reagent for 15 min. Cells were disrupted with 50 strokes of a Dounce with a glass homogenizer on ice. The homogenate was centrifuged at 800×g for 10 min at 4°C to pellet nuclei and unbroken cells. The post-nuclear supernatant was further centrifuged at 12,000×g for 30 min at 4°C; the resulting supernatant was taken as the cytosolic fraction, and the pellet was washed 2 times in isolation reagent and lysed in mitochondrial lysis buffer to yield the mitochondrial fraction. Protein concentrations were determined using a Pierce BCA Protein Assay Kit. Equal amounts of protein from each fraction were analyzed by immunoblotting as described above. Fraction purity was verified in every experiment by probing for VDAC1 or HSP60 (mitochondria) and β-tubulin or actin (cytosol); each fraction was normalized to its compartment-specific loading control.

### Measurement of Intracellular ROS

Total cellular oxidant levels were measured using the oxidation-sensitive fluorescent probe DCFH-DA. Cells were seeded at 2.5 × 10^5^ cells per well in 6-well plates and allowed to attach overnight. Cells were pretreated with the indicated inhibitors for 1 h (concentrations as listed above), after which RSL3 (2 μM, 3 h) and erastin (10 μM, 24 h) were added in the continued presence of the inhibitor. Cells were washed twice with PBS, incubated with 25 μM DCFH-DA for 30 min at 37 °C in the dark, washed three times with PBS to remove the extracellular probe, and harvested by scraping into phenol red-free medium. DCF fluorescence was measured immediately (excitation 485 nm, emission 535 nm) on an EnSpire™ multimode plate reader (PerkinElmer, Waltham, MA, USA).

### Assessment of lipid peroxidation

Lipid peroxidation was measured with the Image-iT^®^ Lipid peroxidation kit (#C10445; Thermo Fisher Scientific, Eugene, OR, USA), based on the ratiometric sensor C11-Bodipy^®^ 581/591^6^. Cells were seeded at 2.5 × 10^5^ cells per well in 6-well plates, pretreated with the indicated inhibitors for 1 h where applicable (concentrations as listed above), after which RSL3 (2 μM, 3 h) and erastin (10 μM, 24 h) were added in the continued presence of the inhibitor. Cells were washed with PBS, detached with trypsin-EDTA, pelleted by centrifugation at 200 × g for 5 min, and resuspended in PBS containing 2 µM C11-BODIPY 581/591 for 30 min at 37 °C in the dark. Oxidation of the polyunsaturated butadienyl moiety shifts the emission peak from ∼590 nm (reduced) to ∼510 nm (oxidized). Cells were analyzed immediately on a BD FACSCanto™ II flow cytometer (BD Biosciences, Heidelberg, Germany); 10000 events were recorded per sample. Debris and doublets were excluded on forward and side scatter. Data were acquired with BD FACSDiva™ software and analyzed in FlowJo v10.1 (BD Biosciences); lipid peroxidation is expressed as the median fluorescence intensity (MFI) of oxidized C11-BODIPY, normalized to the untreated control.

### Measurement of the labile iron pool

The labile iron pool was assessed with Phen Green™ SK diacetate (PG SK; #P14313; Thermo Fisher Scientific, Eugene, OR, USA). PG SK enters cells passively, is hydrolyzed by intracellular esterases to the membrane-impermeant acid, and is fluorescence-quenched upon binding labile metal ions, with greater sensitivity to Fe²⁺ than to Fe³⁺. A decrease in PG SK fluorescence therefore indicates an increase, and an increase in fluorescence a decrease, in the labile iron pool. Cells were seeded in 6-well plates at 2.5 × 10⁵ cells per well one day before treatment, pretreated with the indicated inhibitors for 1 h where applicable, and then treated with RSL3 (2 µM) or erastin (10 µM) for the times indicated in the figure legends. Cells were washed with PBS, detached with trypsin-EDTA, pelleted at 200 × g for 5 min, and resuspended in 500 µL PBS containing 5 µM PG SK for 30 min at 37 °C in the dark. Cells were analyzed immediately on a BD FACSCanto™ II flow cytometer (BD Biosciences, Heidelberg, Germany), recording 10000 events per sample with PG SK detected in the Alexa Fluor channel (488 nm excitation, 530/30 nm emission). Debris and doublets were excluded on forward and side scatter. The specificity of PG SK for chelatable iron was validated previously under the same conditions using deferoxamine⁶. Data were acquired in BD FACSDiva™ software and analyzed in FlowJo v10.1 (BD Biosciences); MFI is expressed as a percentage of the untreated control.

### Quantification of mitochondrial ROS

Mitochondrial superoxide was measured with MitoSOX™ Red (#M36008; Thermo Fisher Scientific, Eugene, OR, USA), as described previously^31^. A172 and U87MG cells were seeded at 2.5 × 10^5^ cells per well in 6-well plates, cultured overnight, and, where applicable, pretreated with the indicated inhibitors for 1 h before treatment with RSL3 (2 µM), erastin (10 µM), or IKE (10 µM) for the times indicated in the figure legends. Cells were washed with PBS, detached with trypsin-EDTA, pelleted at 200 × g for 5 min, and resuspended in PBS containing 2.5 µM MitoSOX™ Red for 30 min at 37 °C in the dark. Cells were analyzed immediately on a BD FACSCanto™ II flow cytometer (BD Biosciences, Heidelberg, Germany), recording 10000 events per sample in the Alexa Fluor channel (488 nm excitation, 585/42 nm emission). Debris and doublets were excluded on forward and side scatter. Data were acquired in BD FACSDiva™ software and analyzed in FlowJo v10.1 (BD Biosciences); MFI is expressed as fold change relative to the untreated control.

### Quantification of mitochondrial Fe²⁺

Mitochondrial ferrous iron was measured with MitoFerroGreen (#M489; Dojindo Molecular Technologies, Kumamoto, Japan), a turn-on fluorescent probe that localizes to mitochondria and increases in fluorescence upon binding Fe²⁺. A172 cells were seeded at 2.5 × 10⁵ cells per well in 6-well plates and cultured overnight, pretreated with the indicated inhibitors for 1 h where applicable, and treated with erastin (10 µM) or IKE (10 µM) for the times indicated in the figure legends. Cells were washed with PBS, detached with trypsin-EDTA, pelleted at 200 × g for 5 min, and resuspended in serum-free medium or HBSS containing 2.5 µM MitoFerroGreen for 30 min at 37 °C in the dark. Cells were analyzed immediately on a BD FACSCanto™ II flow cytometer (BD Biosciences, Heidelberg, Germany), recording 10000 events per sample in the Alexa Fluor channel (488 nm excitation, 530 nm emission). Debris and doublets were excluded on forward and side scatter. Data were acquired in BD FACSDiva™ software and analyzed in FlowJo v10.1 (BD Biosciences); MFI is expressed as a fold change relative to the untreated control.

### Quantification of mitochondrial lipid peroxidation

Mitochondrial lipid peroxidation was measured with MitoPeDPP (#M466; Dojindo Molecular Technologies, Kumamoto, Japan), a mitochondria-targeted, non-fluorescent probe that becomes fluorescent upon oxidation by lipid peroxyl radicals, according to the manufacturer’s protocol. A172 and U87MG cells were seeded at 2.5 × 10⁵ cells per well in 6-well plates and cultured overnight, pretreated with the indicated inhibitors for 1 h where applicable, and treated with RSL3 (2 µM), erastin (10 µM), or IKE (10 µM) for the times indicated in the figure legends. Cells were washed with PBS, detached with trypsin-EDTA, and pelleted at 200 × g for 5 min. Pellets were resuspended in PBS containing 100 nM MitoPeDPP, incubated for 30 min at 37 °C in the dark, washed, and analyzed immediately on a BD FACSCanto™ II flow cytometer (BD Biosciences, Heidelberg, Germany), with MitoPeDPP fluorescence detected using 452 nm excitation and a 470 nm bandpass filter; 10000 events were recorded per sample. Debris and doublets were excluded on forward and side scatter. Data were acquired in BD FACSDiva™ software and analyzed in FlowJo v10.1 (BD Biosciences); MFI is expressed as a fold change relative to the untreated control.

### Measurement of mitochondrial membrane potential (ΔΨm)

ΔΨm was assessed with the MitoProbe™ JC-1 Assay Kit (#M34152; Thermo Fisher Scientific, Eugene, OR, USA) as described previously^59^, with the modifications noted below. A172 cells were seeded at 2.5 × 10⁵ cells per well in 6-well plates and cultured overnight, pretreated with the indicated inhibitors for 1 h where applicable, and treated with erastin (10 µM) for the times indicated in the figure legends. The medium was discarded, cells were washed twice with PBS, and 300 µL of JC-1 working solution was added to each well. Cells were incubated for 20 min at 37 °C in the dark, washed twice with ice-cold PBS, detached with trypsin-EDTA, and resuspended in PBS containing 2% FBS. Samples were analyzed immediately on a BD FACSCanto™ II flow cytometer (BD Biosciences, Heidelberg, Germany), recording 10000 events per sample; JC-1 monomers were detected using 488 nm excitation with a 530/30 nm bandpass filter and JC-1 aggregates using 488 nm excitation with a 585/42 nm bandpass filter. Debris and doublets were excluded on forward and side scatter. Data were acquired in BD FACSDiva™ software and analyzed in FlowJo v10.1 (BD Biosciences). ΔΨm is expressed as the ratio of aggregate (red) to monomer (green) fluorescence, normalized to the untreated control.

### Fluorescence live cell imaging

GBM cells were seeded in 6-well plates/glass-bottom dishes and treated with RSL3 (2 µM) for 3 h at 37 °C or erastin (10 µM) for 24 h at 37 °C. During the final 30 min of treatment, cells were loaded with 2.5 µM MitoSOX™ Red or 2.5 µM MitoFerroGreen in complete growth medium at 37 °C in the dark, with Hoechst 33258 (µg mL⁻¹) added for the final 15 min. Cells were washed three times with PBS, overlaid with phenol red-free medium, and imaged immediately on an IX73 inverted fluorescence microscope (Olympus, Tokyo, Japan) with a 20× objective. MitoFerroGreen was imaged with the FITC filter set, MitoSOX™ Red with the Texas Red filter set, and Hoechst with the DAPI filter set. All images within an experiment had identical exposure, gain, and illumination settings and were processed identically.

### Confocal co-localization imaging

A172 cells were seeded at 1 × 10⁵ cells per dish in 35 mm high glass-bottom µ-Dishes (#81156; ibidi GmbH, Gräfelfing, Germany) and cultured for 24 h, then treated with erastin (10 µM) for the times indicated in the figure legends. During the final 30 min of treatment, cells were co-stained with 2.5 µM MitoFerroGreen and 50 nM LysoTracker™ Deep Red (#12492; Thermo Fisher Scientific) in complete growth medium at 37 °C in the dark. Cells were washed once with PBS and imaged live in phenol red-free medium at 37 °C / fixed in 4% formaldehyde in PBS for 15 min at 37 °C and washed three times with PBS. Images were acquired on a Leica Stellaris 8 confocal microscope (DMI8; Leica Microsystems GmbH, Wetzlar, Germany). The images were analyzed using LAS X software.

### Transmission Electron Microscopy (TEM)

A172 cells were pretreated with MitoTEMPO, treated with erastin (10 µM), harvested, pelleted, and washed twice with PBS before cryo-fixation. Cell pellets were rapidly cryo-fixed within milliseconds at 2,000 bars under liquid nitrogen using a high-pressure freezer (HPF; Leica Microsystems, Germany). After freezing, the specimen pod was released into liquid nitrogen; under liquid nitrogen, the flat specimen carrier was separated from the pod with pre-cooled fine-tipped tweezers and transferred to a cryo-storage box. Freeze substitution was performed in a Leica EM AFS2 unit (Leica Microsystems, Heerbrugg, Switzerland) in 10 mL cold, dry absolute acetone containing 1% (w/v) osmium tetroxide, 0.5% (w/v) uranyl acetate and 5% (v/v) distilled water. Samples were warmed from -90 °C to 0 °C at 2 °C h⁻¹, with 8 h holds at −60 °C and at −30 °C, then brought to room temperature in a sealed container to prevent condensation and rinsed in absolute acetone (3 × 5 min). Specimens were infiltrated with 30%, 60%, and 100% Epon resin for 3 h per step. After exchanging with fresh Epon, the samples were embedded in 1 mL Eppendorf® tube lids and polymerized at 60 °C for 24 h. Ultrathin sections were cut at room temperature using an ultramicrotome equipped with a diamond knife and examined using a Talos F200X TEM operating in STEM mode.

### VDAC1 cross-linking assay

VDAC1 oligomerization was assessed by chemical cross-linking with ethylene glycol bis(succinimidyl succinate) (EGS; #21565, Thermo Fisher Scientific) as described previously^31^, with the modifications noted below. Briefly, cells were harvested, washed twice with cold PBS (pH 8.0), and centrifuged at 1000 g for 5 min at 4 °C. Pellets were resuspended in 250 µL PBS (pH 8.0) containing 0.5 mM EGS (freshly prepared from a 5 mM stock in DMSO) and incubated for 30 min at 37 °C. Cross-linking was quenched by adding 5 µL of 1.5 M Tris-HCl, pH 7.8 (≈29 mM final), followed by 15 min at 37 °C. Cells were lysed in the lysis buffer described above, and protein concentration was determined by BCA assay. Equal amounts of protein were heated at 100 °C for 5 min, resolved on 10-15% SDS-PAGE, and immunoblotted with anti-VDAC1 antibody (Supplementary Table 1a). Monomeric (∼32 kDa), dimeric (∼64 kDa), trimeric (∼96 kDa), and higher-order VDAC1 species were detected, and blots were imaged on a GeneGnome Imaging System (Syngene, MD, USA).

### Plasmids and transient transfection

pCMV6-Myc-DDK-tagged p38α (MAPK14, #RC206605), pCMV6-Myc-DDK-tagged JNK1 (MAPK8, #RC218407), and the corresponding pCMV Entry-Myc-DDK empty vector (#PS100001) were obtained from OriGene Technologies (Rockville, MD, USA). pMT3-p38 (MAPK14) was a gift from John Kyriakis (Addgene plasmid #12658; RRID: Addgene_12658). DNA transfection was performed using the EndoFectin™ Max transfection reagent (#EF013/EF014; GeneCopoeia, Rockville, MD, USA) according to the manufacturer’s protocol. A172 (1 × 10⁵) or U87MG (2 × 10⁵) cells were seeded in 6-well plates and transfected 24 h later with 1 µg of plasmid DNA per well using EndoFectin™ Max (# EF013/EF014; GeneCopoeia, Rockville, MD, USA) at a reagent-to-DNA ratio of 1:1 in Opti-MEM, following the manufacturer’s protocol. The medium was replaced after 24 h, and cells were used for downstream assays. Overexpression was confirmed in each experiment by immunoblotting with anti-DDK and anti-p38α/JNK1 antibodies (Supplementary Table 1a). Empty vector-transfected cells served as controls throughout.

### siRNA transfection

SignalSilence® p38 MAPK siRNA I (#6564S), SignalSilence® SAPK/JNK siRNA I (#6232S) and SignalSilence® Control siRNA (unconjugated; #6568S) were obtained from Cell Signaling Technology (Danvers, MA, USA) (Supplementary Table 1b). siATG5 (#Sc-41445) was purchased from Santa Cruz Biotechnology (Dallas, TX, USA). Sequences are proprietary. A172 (1 × 10⁵ cells per well) and U87MG (2 × 10⁵ cells per well) cells were seeded in 6-well plates and transfected at ∼50% confluence with 30 nM siRNA using HiPerFect transfection reagent (#301705; Qiagen Valencia, CA, USA), according to the manufacturer’s protocol. Control siRNA was transfected in parallel at the same concentration. The medium was replaced 24 h after transfection. For RSL3 experiments, cells were treated with RSL3 (2 µM) for 3 h, and lysates were collected 27 h after transfection. For erastin experiments, the medium was replaced 24 h after transfection, and cells were treated with erastin (10 µM) for a further 24 h, with collection 48 h after transfection. Knockdown of p38 and ATG5 was confirmed by immunoblotting in every experiment. JNK knockdown was confirmed with a pan-JNK antibody (JNK (D-2), Santa Cruz sc-7345), which detects JNK1, JNK2 and JNK3; the reduction was confined to the 46 kDa species, consistent with selective loss of JNK1. This reagent is accordingly designated siJNK1 throughout.

### Lentiviral-mediated shRNA transduction of JNK1

U87MG and A172 cells were transduced with lentiviral vectors expressing a human shRNA targeting JNK1 (MAPK8, #TL320484) or non-targeting scrambled control particles (#TR30021), both from OriGene Technologies (Rockville, MD, USA) (Supplementary Table 1b). Cells were seeded in 12-well plates at 5 × 10⁴ cells per well, grown to ∼50% confluence, and supplemented with polybrene (5 µg/mL) on the day of viral infection. The virus-containing medium was replaced after 24 h, and cells were placed under selection with 0.1-0.3 mg/mL puromycin dihydrochloride for 2 weeks; selected cells were then maintained in 0.1 mg/mL puromycin. Stable polyclonal populations were used for all experiments. Knockdown was confirmed by immunoblotting with a pan-JNK antibody (JNK (D-2), Santa Cruz sc-7345), which detects JNK1, JNK2 and JNK3; the reduction was confined to the 46 kDa species.

### RNA sequencing analysis

#### RNA isolation and purification

Total RNA was extracted from A172 (1 × 10^6^ cells in a 3 mL plate) treated with vehicle (control, n = 3) or erastin (10 μM, 24 h, n = 3) using the RNeasy Mini kit (#74104; Qiagen, Valencia, CA, USA), according to the manufacturer’s instructions. Replicates were independent biological replicates. RNA purity was assessed on a NanoDrop 2000 spectrophotometer (Thermo Fisher Scientific, Waltham, MA, USA); all samples had A260/280 ≥ 1.8 and A260/230 ≥ 2.0.

#### Library preparation and sequencing

RNA integrity was assessed on a BioAnalyzer 2100 (Agilent Technologies, Inc., Santa Clara, CA, USA) by RNA Integrity Number (RIN) on a BioAnalyzer 2100 (Agilent Technologies, Santa Clara, CA, USA). RNA was quantified on a Qubit 4 fluorometer (Thermo Fisher Scientific). Libraries were prepared from 250 ng total RNA with the NEBNext® Ultra™ II RNA Library Prep Kit for Illumina (#E7770L; New England Biolabs, Ipswich, MA, USA) following the manufacturer’s protocol. Poly(A) RNA was selected with oligo(dT) magnetic beads, fragmented, and reverse-transcribed with random primers to generate first-strand cDNA, followed by second-strand synthesis. Double-stranded cDNA was end-repaired, A-tailed, ligated to NEBNext® adapters, and amplified for 12 PCR cycles, yielding libraries of 350-400 bp including adapters. Library size distribution and purity were confirmed on the BioAnalyzer 2100, and pooled libraries were quantified by qPCR with the KAPA Library Quantification Kit for Illumina (#KK4835; Kapa Biosystems, Wilmington, MA, USA). Libraries were sequenced on an Illumina NextSeq 500/550 using a Mid Output v2 kit (150 cycles; 2 × 75 bp paired-end; Illumina, San Diego, CA, USA), generating 22 million paired reads per sample on average.

#### Bioinformatic Analysis

Raw FASTQ files were assessed using FastQC v0.11.5 and trimmed with Trimmomatic v0.36 using the parameters ILLUMINACLIP:trimmomatic_adapter.fa:2:30:10, TRAILING:3, LEADING:3, SLIDINGWINDOW:4:15, and MINLEN:36^60^. Trimmed reads were further processed using Fastp to remove poly-G tails and NextSeq-specific artifacts^61^, followed by re-evaluation with FastQC v0.11.5. Reads were aligned to the human reference genome GRCh38.p4 using HISAT2 with default parameters and the -dta flag^62^. SAM files were converted to sorted BAM files using SAMtools v1.3.1^63^. Gene-level read counts were generated using HTSeq-count v0.6.1p1 with parameters (-s no -t exon -i gene_id)^64^. Transcript abundance was estimated using StringTie v1.3.0, followed by transcriptome merging and re-quantification using the merged GTF file^63^. RNA-seq quality metrics were generated using Qualimap v2.2.2^65^. DEGs analysis between erastin and control samples was performed using DESeq2 via the NASQAR web-based platform^66^, with surrogate variable analysis applied for batch-effect correction. Volcano plots and heatmaps were generated using Galaxy and pheatmap packages. Heatmaps and bar plots were generated (P < 0.05) for selected DEGs associated with MAPK, calcium, and ferroptosis cell death-related pathways. GO pathway analyses were performed using the ShinyGO 0.80 tool.

#### Xenograft tumor studies

All animal-related procedures were conducted in accordance with the *Guide for the Care and Use of Laboratory Animals* (8th edition)^67^ and approval provided by the Institutional Animal Care and Use Committee at New York University Abu Dhabi (NYUAD-IACUC, Protocol number 21-0005). Female BALB/c nude mice (8 weeks old, 25.5 ± 1.3 g) were obtained from The Jackson Laboratory, Bar Harbor, ME, US, and maintained under specific pathogen-free conditions in the NYUAD Vivarium. Animals were kept in air-filtered cages at 19 ± 3 °C and 50% relative humidity, with a 12 h light/dark cycle and unrestricted access to standard chow (Research Diets, New Brunswick, NJ) and water *ad libitum.* Before implantation, A172 cells were screened for infectious agents using the Cell Line Examination and Report PCR panel (Charles River Laboratories, USA; non-GLP, research use only). Subsequently, A172 cells (1 × 10⁷ in 100 µL) were inoculated subcutaneously into the right flank of each mouse. Animals were monitored daily for potential signs of treatment-related toxicity. Tumor volume was measured using high-precision calipers (Thermo Fisher, USA) and tumor volume was calculated using the following formula: Tumor volume (mm^3^) = (length × width^2^)/2; body weight was recorded at the same intervals. Once the tumor attained a volume of ∼50 mm^3^, animals were randomly divided into three treatment groups (4 mice/group): (1) Control, (2) IKE, and (3) IKE+MitoTEMPO. The respective treatments consisted of saline containing 0.02% DMSO, IKE (23 mg/kg)^68^, or MitoTEMPO (0.7 mg/kg)^69^, administered intraperitoneally (i.p.) in a total volume of 100 µL once every two days for 30 days. For IKE administration, the initial stock solution was prepared by dissolving IKE in DMSO, then formulating it with PEG 400 and saline. The resulting formulation was appropriately diluted to achieve a final DMSO concentration of 0.02% in the IKE injection solution. Tumor volume and body weight were recorded using a digital caliper and a digital scale (Magnusson Stainless Steel Metric Digital Caliper (23 cm) was obtained from Screwfix Direct Limited, Somerset, UK). At the end of the experiment, mice were euthanized by CO₂ asphyxiation followed by cervical dislocation, and tumors were excised to record the final tumor volume and mass. Heart, lung, liver, spleen, kidneys, and tumor tissue were processed for subsequent analyses. Tissue samples were either fixed in 10% neutral-buffered formalin and paraffin-embedded, followed by hematoxylin and eosin staining using established histological procedures^70^.

#### Statistics and reproducibility

Loss-of-function experiments used a single validated siRNA or shRNA per target. Specificity was supported by concordant results obtained with structurally distinct pharmacological inhibitors and, for p38α, with two independent expression constructs in different vector backbones. Key findings were reproduced in two glioblastoma cell lines, A172 and U87MG.

Data are presented as mean ± s.d. of three biologically independent experiments; n values are given in each figure legend. Data were assumed to follow a normal distribution, but this was not formally tested. Analyses were performed in GraphPad Prism v10.6.1 (GraphPad Software, San Diego, CA, USA). Comparisons between two groups used two-tailed unpaired Student’s t-tests; comparisons among three or more groups used one-way ANOVA with Bonferroni post hoc correction; and tumor growth and body weight changes were analyzed by two-way repeated-measures ANOVA with Tukey’s post hoc multiple-comparison test. The test applied to each panel is stated in the corresponding figure legend. Exact P values are shown in the figures rather than significance asterisks, and *P* < 0.05 was considered significant.

Immunoblots were repeated three times with similar results; representative blots are shown, and uncropped scans are provided in the Source Data file. Figures were assembled in Adobe Illustrator v30.5.1 (Adobe Inc., San Jose, CA, USA), with no adjustments applied selectively to any part of an image.

## Data availability

The RNA-seq data generated in this study have been deposited in the Gene Expression Omnibus under accession number (GSE358921). The previously published RSL3 dataset is available under accession GSE267823⁶. The original uncropped western blots for Figs. 1–7 and Supplementary Figs. 1-7, together with the numerical source data underlying all graphs, are provided in the Source Data file. Any additional information required to reanalyze the data reported in this paper is available from the corresponding author on request.

### Acknowledgments

This work was supported by NYU Abu Dhabi Research Grant AD252, awarded to S.G., and in part by the ASPIRE Award for Research Excellence (Grant no. S1158). We also acknowledge the support of the NYU Abu Dhabi Core Technology Platform. Graphical illustrations were created with BioRender.com.

## Authors contributions

K.S. conceptualized the study, designed and performed the experiments, and analyzed the data. K.S. generated the stable knockdown lines and the MAPK overexpression constructs, with assistance from S.P. and A.A.N. S.P. performed and analyzed the JC-1 experiments. A.A. and S.T. performed transmission electron microscopy. M.S. performed RNA sequencing and assisted with flow cytometry. N.D. and M.A. performed the bioinformatic analysis, and K.S. contributed to its interpretation. K.S. and P.L. designed the animal experiments, P.L. performed them, and M.M. supervised the animal work. P.L. assisted with confocal image acquisition. S.G. supervised the project. S.G., F.T., A.R.C., S.P., A.A., and A.A.N. contributed to study design. K.S. wrote the manuscript with input from S.G., F.T., A.R.C., S.P., A.A., A.A.N., P.L., and M.M. All authors commented on and approved the final manuscript.

## Supplementary Figures

**Supplementary Fig. 1.**
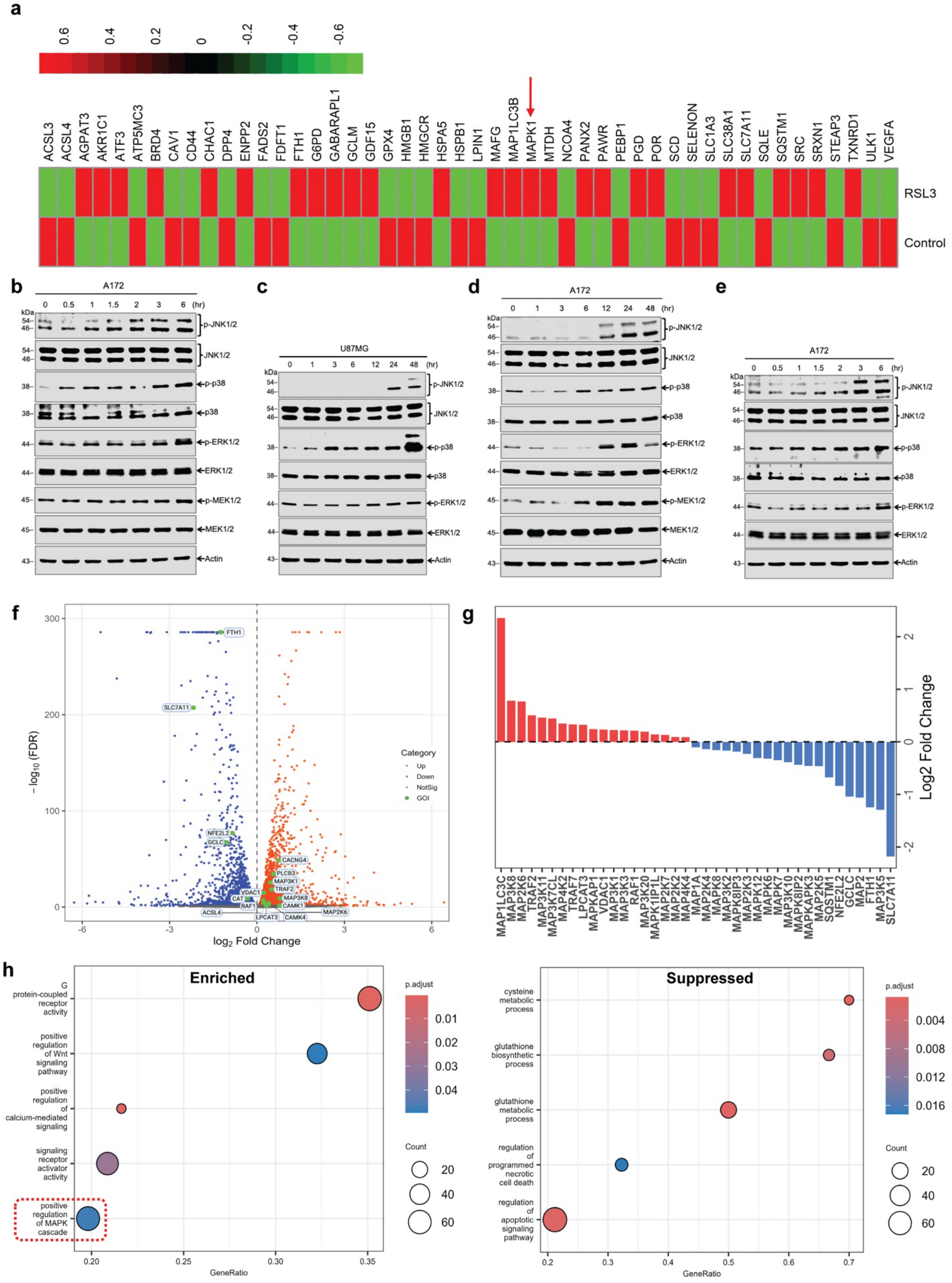
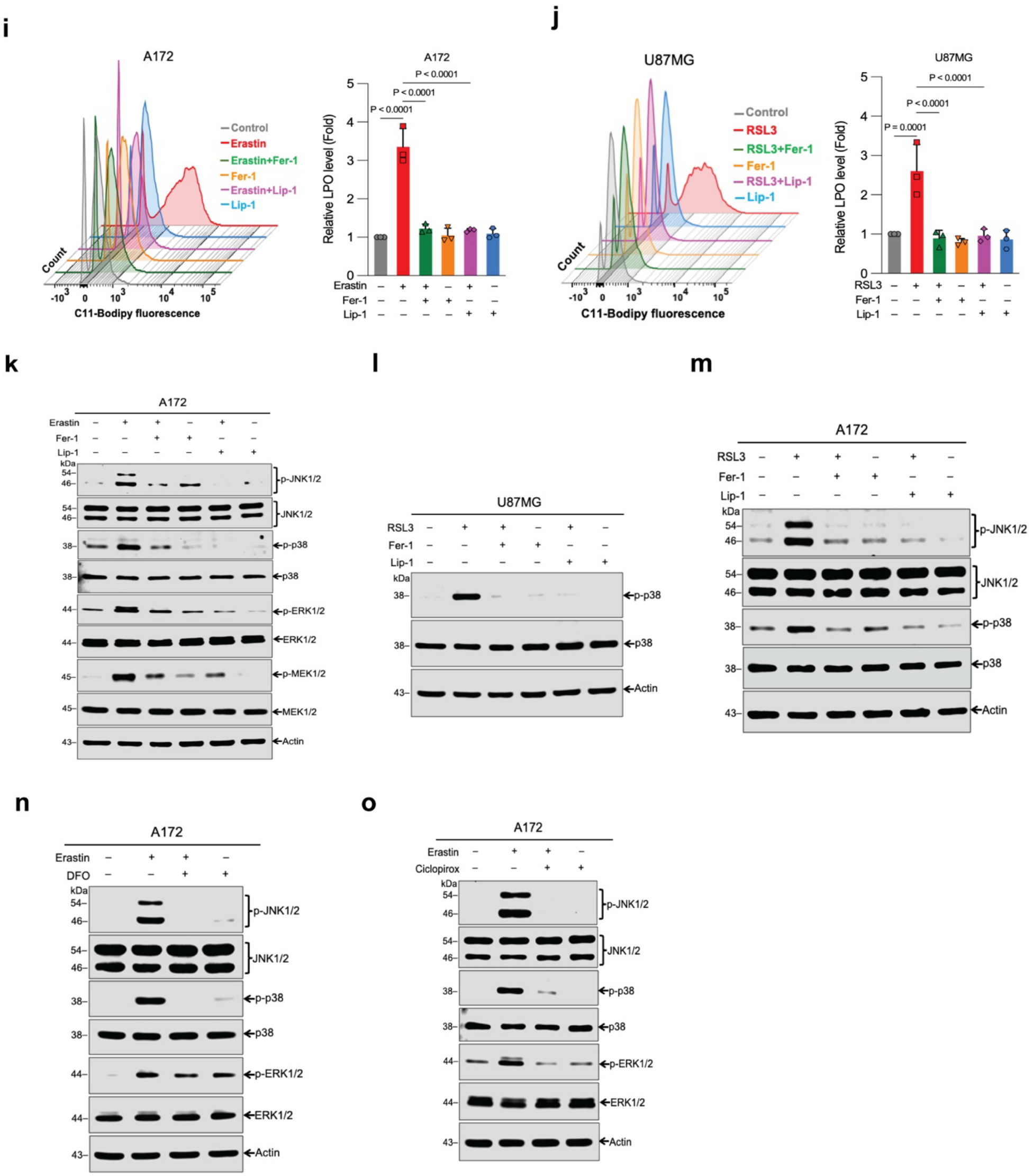
Ferroptotic stimuli activate MAPK signaling in GBM cells. **a** Heatmap of ferroptosis-related differentially expressed genes (DEGs) in U87MG cells treated with RSL3, from our previously published transcriptomic dataset (GSE267823)^6^. Values are row-scaled z-scores of normalized expression; rows were clustered by hierarchical clustering using Euclidean distance and complete linkage. DEGs were defined as adjusted *P* < 0.05 and log₂ fold change. The red arrow indicates *MAPK1*. **b**-**e** Immunoblot analysis of phosphorylated and total JNK, p38, ERK1/2 and MEK1/2 in A172 and U87MG cells treated with RSL3 (2 µM; **b**, **c**), erastin (10 µM; **d**) or ML210 (2.5 µM; **e**) for the indicated times. **f, g** RNA-seq analysis of A172 cells treated with erastin (10 µM, 24 h). Differential expression identified 7,043 DEGs (3,685 up, 3,358 down) between control and erastin-treated cells. **f** Volcano plot of log₂ fold change against -log₁₀ *P* value (*n* = 3 biologically independent samples). Red, blue, and grey denote significantly upregulated, significantly downregulated, and non-significant genes, respectively. Genes of interest (GOI) are enclosed by the green box. Exact *P* values are provided in Supplementary Data 1. **g** Log₂ fold changes for ferroptosis- and MAPK-network-related genes (*n* = 3 biologically independent samples), labeled with gene symbols; upregulated genes in red, downregulated in blue. Ferroptosis-associated genes were identified using FerrDb (https://www.zhounan.org/ferrdb/v3/pages/browse.html). **h** Gene Ontology biological process enrichment analysis of upregulated DEGs in erastin-treated versus control A172 cells, performed with DAVID v6.8 against all genes detected in the dataset as background, with Benjamini-Hochberg correction. The red dotted box highlights positive regulation of the MAPK cascade (GO:0043410) as the most enriched term; fold enrichment and false discovery rate are indicated. **i**, **j** Cellular lipid peroxidation assessed with C11-BODIPY 581/591 in U87MG cells pretreated with ferrostatin-1 (10 µM) or liproxstatin-1 (1 µM) and then treated with erastin (10 µM, 24 h; **i**) or RSL3 (2 µM, 3 h; **j**). Representative plots (left), quantification of the oxidised:reduced ratio (right). **k**-**o** Immunoblot analysis of phosphorylated and total JNK, p38, ERK1/2 and MEK1/2 in GBM cells pretreated with ferrostatin-1 (10 µM) or liproxstatin-1 (1 µM) and treated with erastin (10 µM, 24 h; **k**) or RSL3 (2 µM, 3 h; **l, m**) or, or pretreated with deferoxamine (100 µM; **n**) or ciclopirox (10 µM; **o**) and treated with erastin (10 µM, 24 h). β-actin served as a loading control; blots are representative of three independent experiments, with uncropped images in the Source Data file. Quantitative data are mean ± s.d. of *n* = 3 independent experiments; one-way ANOVA with Bonferroni’s post hoc test.

**Supplementary Fig. 2.**
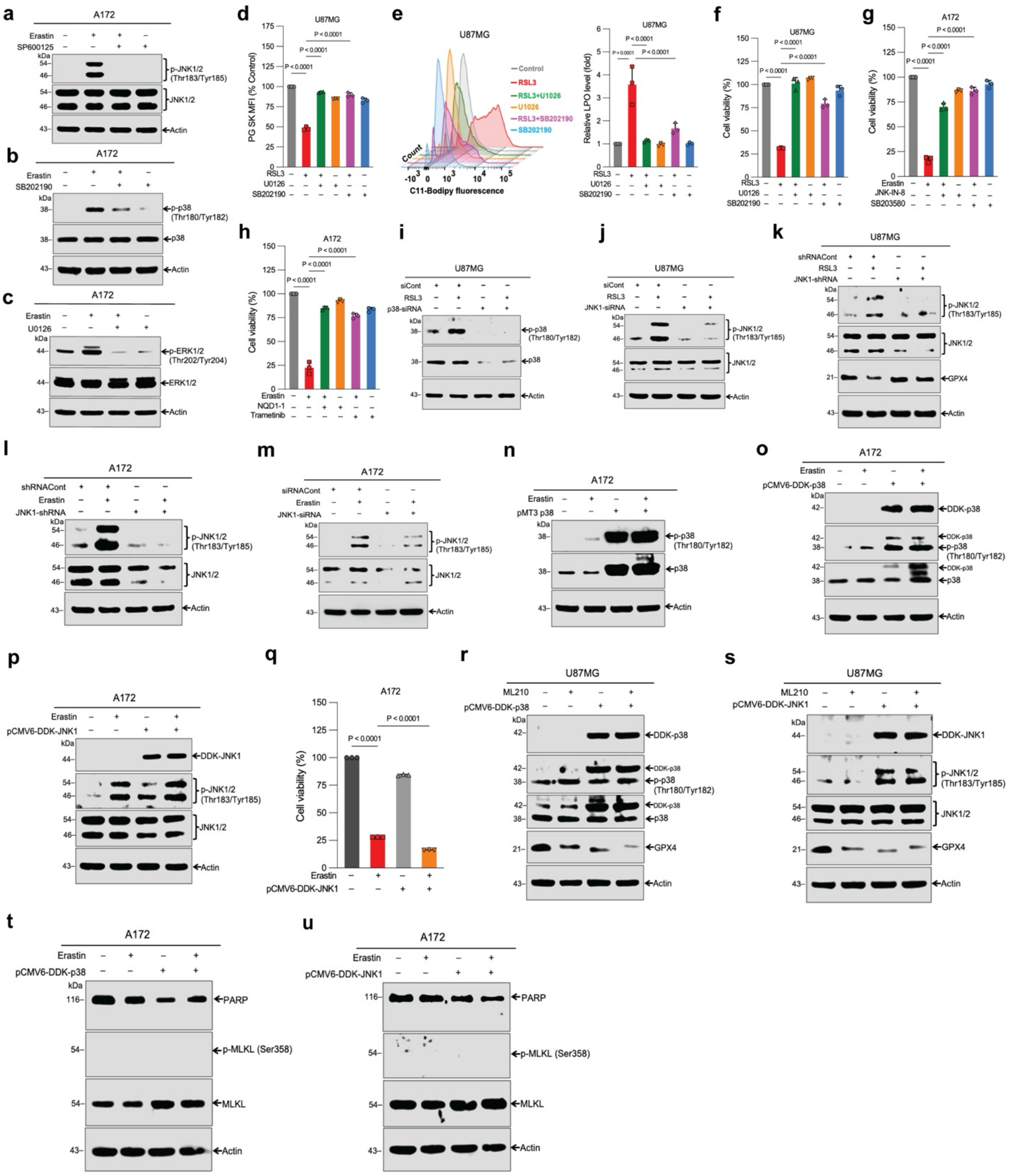
Validation of pharmacological and genetic manipulation of MAPK signaling in GBM cells. **a**-**c** A172 cells were treated with erastin (10 µM, 24 h) with or without SP600125 (JNK, 15 µM; **a**), SB202190 (p38, 20 µM; **b**), or U0126 (MEK1/2, 15 µM; **c**). Immunoblot analysis of phosphorylated JNK1/2 (Thr183/Tyr185), p38 (Thr180/Tyr182) and ERK1/2 (Thr202/Tyr204) confirming inhibitor efficacy. **d**-**f** U87MG cells treated with RSL3 (2 µM, 3 h) with or without U0126 (15 µM) or SB202190 (20 µM). **d** Labile iron pool (Phen Green SK), as a percentage of untreated control. **e** Lipid peroxidation (C11-BODIPY 581/591), quantified as the oxidised:reduced ratio. **f** Cell viability (MTT assay). **g**, **h** Cell viability (MTT assay) in A172 cells treated with erastin (10 µM, 24 h) with or without JNK-IN-8 (1 µM), SB203580 (15 µM), NQDI-1 (1 µM) or trametinib (50 nM). **i**-**m** Immunoblot validation of knockdown efficiency for p38α (MAPK14) in U87MG cells transfected with siRNA targeting p38α or alongside non-targeting controls, then treated with RSL3 (2 µM, 3 h; **i**). **j**-**m** Immunoblot validation of JNK1 knockdown in U87MG and A172 cells transfected with JNK1 siRNA (**j**, **m**) or stably transduced with shJNK1 (**k**, **l**), then treated with RSL3 (2 µM, 3 h; **j**, **k**) or erastin (10 µM, 24 h; **l**, **m**). **n**-**p**, **r**, **s** Immunoblot confirmation of expression and activation of p38α (**n**, **o**, **r**) and JNK1 (**p**, **s**). GBM cells were transfected with pMT3-p38, pCMV6-DDK-p38 or pCMV6-DDK-JNK1, or empty vector, then treated with erastin (10 µM, 24 h) or ML210 (2.5 µM, 3 h). In **o** and **r**, arrows indicate DDK-tagged p38α (∼42 kDa) and endogenous p38 (∼38 kDa); the tagged protein is detected by the DDK, phospho-p38, and total-p38 antibodies. **q** Cell viability (MTT assay) in A172 cells expressing pCMV6-DDK-JNK1 and treated with erastin (10 µM, 24 h). **t**, **u** Immunoblot analysis of PARP, phosphorylated and total MLKL in A172 cells transfected with pCMV6-DDK-p38 (**t**) or pCMV6-DDK-JNK1 (**u**) and treated with erastin (10 µM, 24 h). β-actin served as a loading control; blots are representative of three independent experiments, with uncropped images in the Source Data file. Quantitative data in **d**-**h** and **q** are mean ± s.d. of *n* = 3 independent experiments; one-way ANOVA with Bonferroni’s post hoc test.

**Supplementary Fig. 3.**
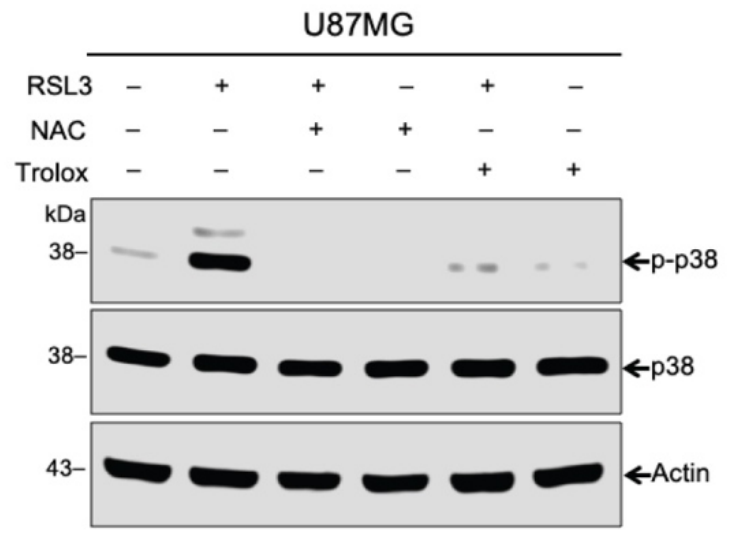
Antioxidants suppress ferroptosis-induced MAPK phosphorylation in U87MG cells. Immunoblot analysis of phosphorylated and total p38 in U87MG cells pretreated with NAC (2.5 mM) or Trolox (1 mM) and then treated with RSL3 (2 µM, 3 h). β-actin served as a loading control. Blots are representative of three independent experiments, and uncropped images are provided in the Source Data file.

**Supplementary Fig. 4.**
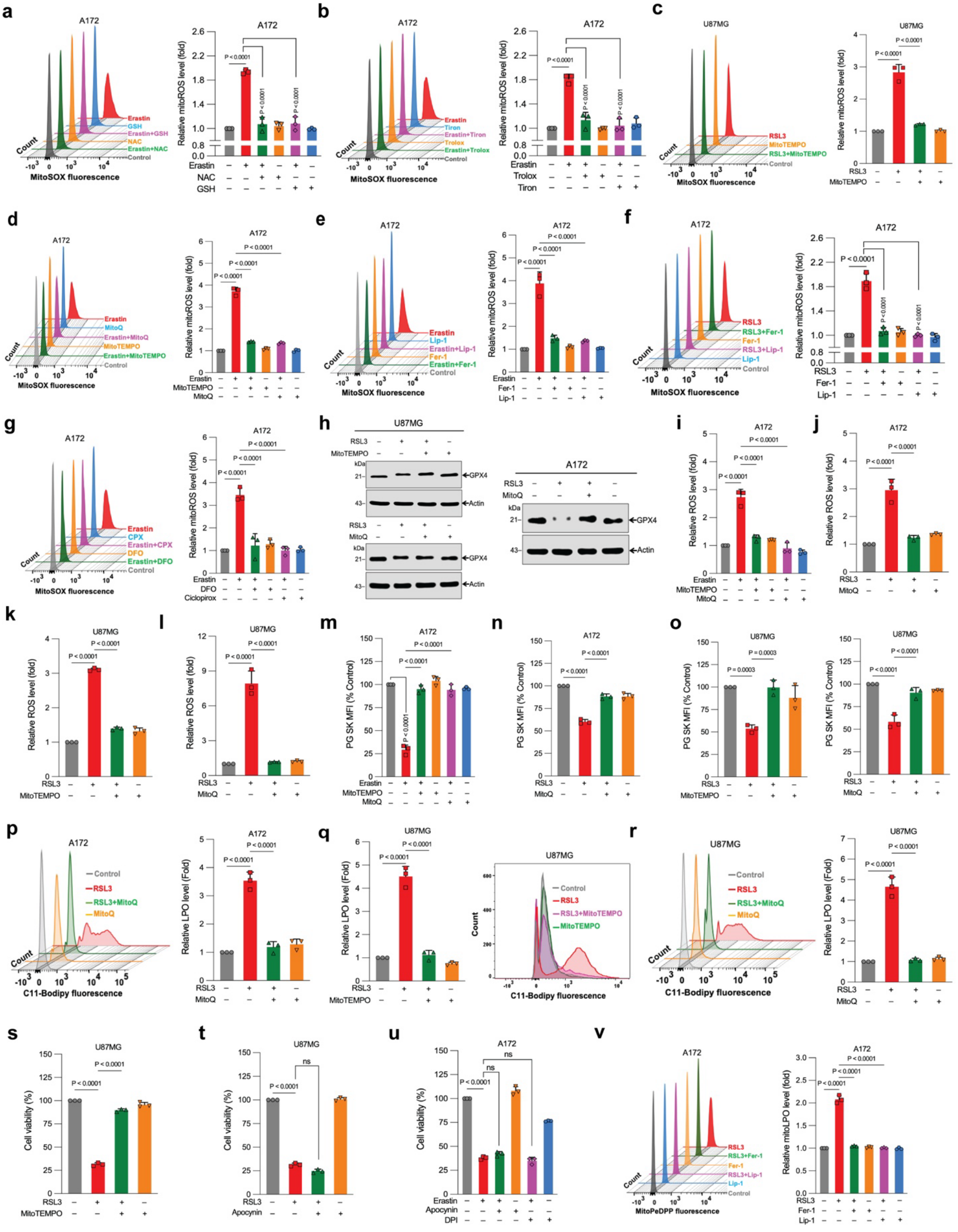
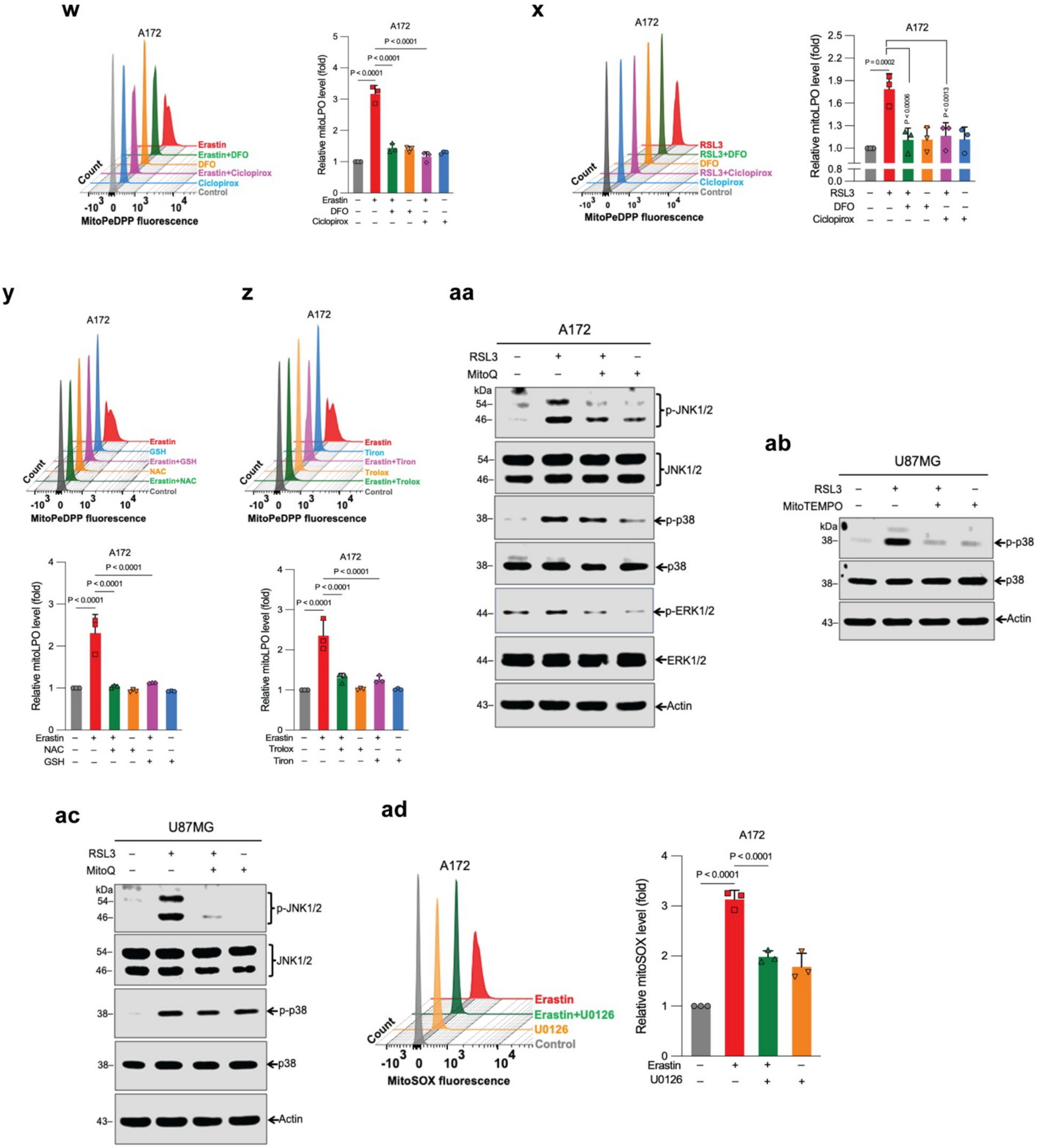
Mitochondrial ROS drive erastin- and RSL3-induced ferroptosis. **a**-**g** Mitochondrial superoxide (MitoSOX Red) in A172 and U87MG cells pretreated with NAC (2.5 mM) or GSH (2.5 mM; **a**), Trolox (1 mM) or Tiron (1 mM; **b**), MitoTEMPO (10 µM) or MitoQ (1 µM; **c, d**), Fer-1 (10 µM) or Lip-1 (1 µM; **e**, **f**), or DFO (100 µM) or Ciclopirox (10 µM; **g**), then treated with RSL3 erastin (10 µM, 24 h; **a, b, d, e** and **g**) or (2 µM, 3 h; **c, f**) **h** Immunoblot analysis of GPX4 in U87MG and A172 cells pretreated with MitoTEMPO (10 µM) or MitoQ (2 µM) and treated with RSL3 (2 µM, 3 h). **i**-**l** Cellular probe oxidation (DCFH-DA) in A172 (**i** and **j**) and U87MG (**k** and **l)** cells pretreated with MitoTEMPO (10 µM) or MitoQ (2 µM) and treated with erastin (10 µM, 24 h) or RSL3 (2 µM, 3 h). **m**-**o** Labile iron pool (Phen Green SK), as a percentage of untreated control, in cells pretreated and treated as in **i**-**l**. **p**-**r** Cellular lipid peroxidation (C11-BODIPY 581/591), quantified as the oxidised:reduced ratio, in cells pretreated and treated as in **i**-**l**. **s** Cell viability (MTT assay) in cells pretreated and treated as in **i**-**l**. **t**, **u** Cell viability (MTT assay) in cells pretreated for 1 h with apocynin (50 µM) or diphenyleneiodonium (DPI) (0.5 µM), then treated with RSL3 (2 µM, 24 h; **t**) or erastin (10 µM, 24 h; **u**). **v**-**z** Mitochondrial lipid peroxidation (MitoPeDPP) in A172 cells pretreated with Fer-1 (10 µM) or Lip-1 (1 µM; **v**), DFO (100 µM) or Ciclopirox (10 µM; **w**, **x**), NAC (2.5 mM) or GSH (2.5 mM; **y**), or Trolox (1 mM) or Tiron (1 mM; **z**), then treated with RSL3 (2 µM, 3 h; **v**, **x**) or erastin (10 µM, 24 h; **w**, **y** and **z**). **aa**-**ac** Immunoblot analysis of phosphorylated and total JNK, p38, and ERK1/2 in GBM cells pretreated with MitoQ (2 µM; **aa**) or MitoTEMPO (10 µM; **ab, ac**) and treated with RSL3 (2 µM, 3 h). **ad** Mitochondrial superoxide (MitoSOX Red) in A172 cells treated with erastin (10 µM, 24 h) with or without U0126 (15 µM). Flow cytometry panels: representative plots (left), quantification (right). β-actin served as a loading control for immunoblots; blots are representative of three independent experiments, with uncropped images in the Source Data file. Quantitative data are mean ± s.d. of *n* = 3 independent experiments; one-way ANOVA with Bonferroni’s post hoc test.

**Supplementary Fig. 5.**
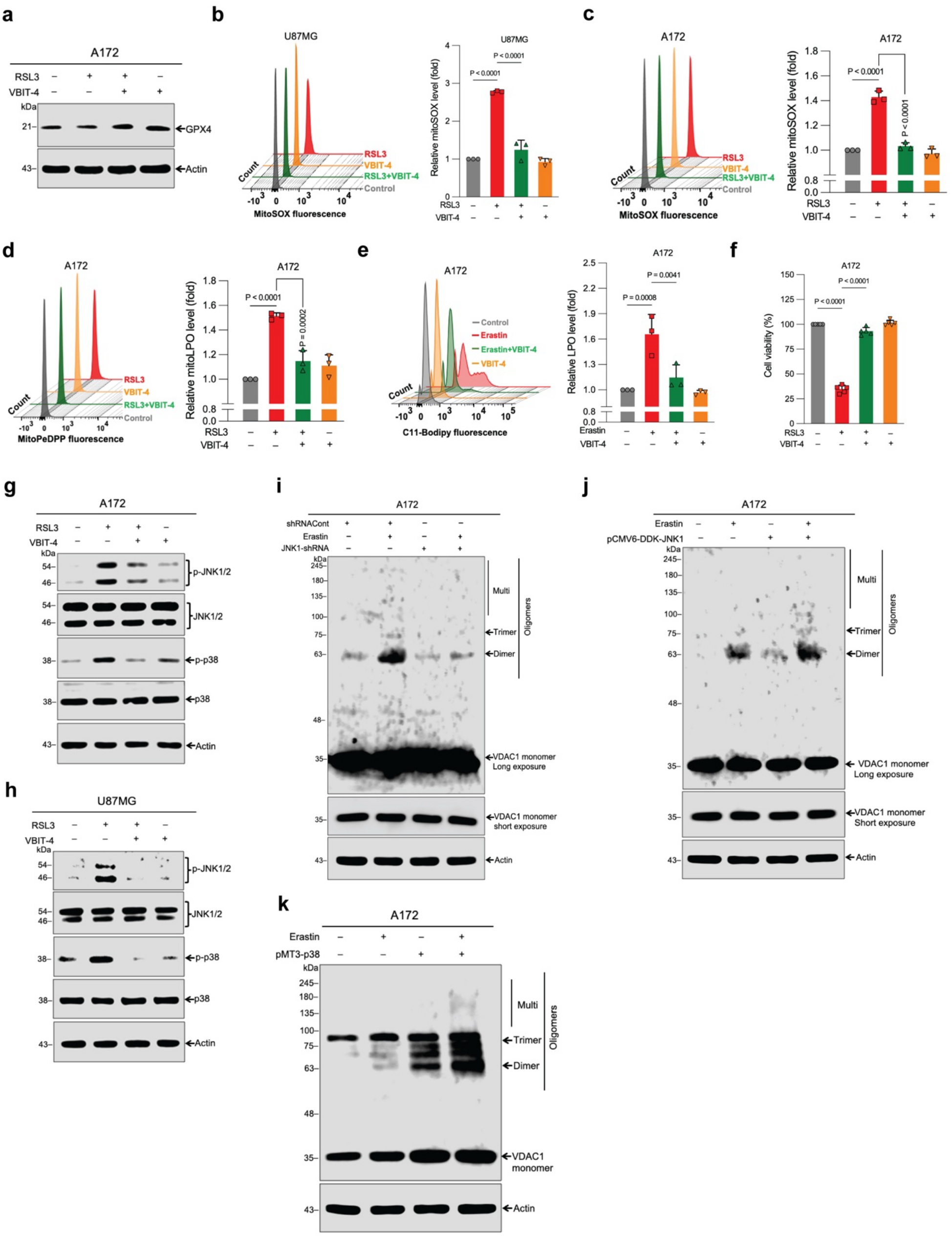
VDAC1 oligomerization promotes ferroptosis and MAPK activation in GBM cells. **a**-**f** GBM cells pretreated with the VDAC1 oligomerization inhibitor VBIT-4 (10 µM), then treated with RSL3 (2 µM, 3 h; **a**-**d** and **f**) or erastin (10 µM, 24 h; **e**). **a,** Immunoblot analysis of GPX4. **b, c** Mitochondrial superoxide (MitoSOX Red). **d** Mitochondrial lipid peroxidation (MitoPeDPP). **e** Cellular lipid peroxidation (C11-BODIPY 581/591), quantified as the oxidised:reduced ratio. **f** Cell viability (MTT assay). **g**, **h** Immunoblot analysis of phosphorylated and total JNK and p38 in A172 (**g**) and U87MG (**h**) cells pretreated with VBIT-4 (10 µM) and treated with RSL3 (2 µM, 3 h). **i**-**k** Immunoblot analysis of VDAC1 expression and oligomerization in A172 cells stably transduced with shJNK1 (**i**) or transfected with pCMV6-DDK-JNK1 (**j**) or pMT3-p38 (**k**), then treated with erastin (10 µM, 24 h). Cells were cross-linked with EGS (500 µM, 15 min) before lysis. Flow cytometry panels: representative plots (left), quantification (right). β-actin served as a loading control; blots are representative of three independent experiments, with uncropped images in the Source Data file. Quantitative data are mean ± s.d. of *n* = 3 independent experiments; one-way ANOVA with Bonferroni’s post hoc test.

**Supplementary Fig. 6.**
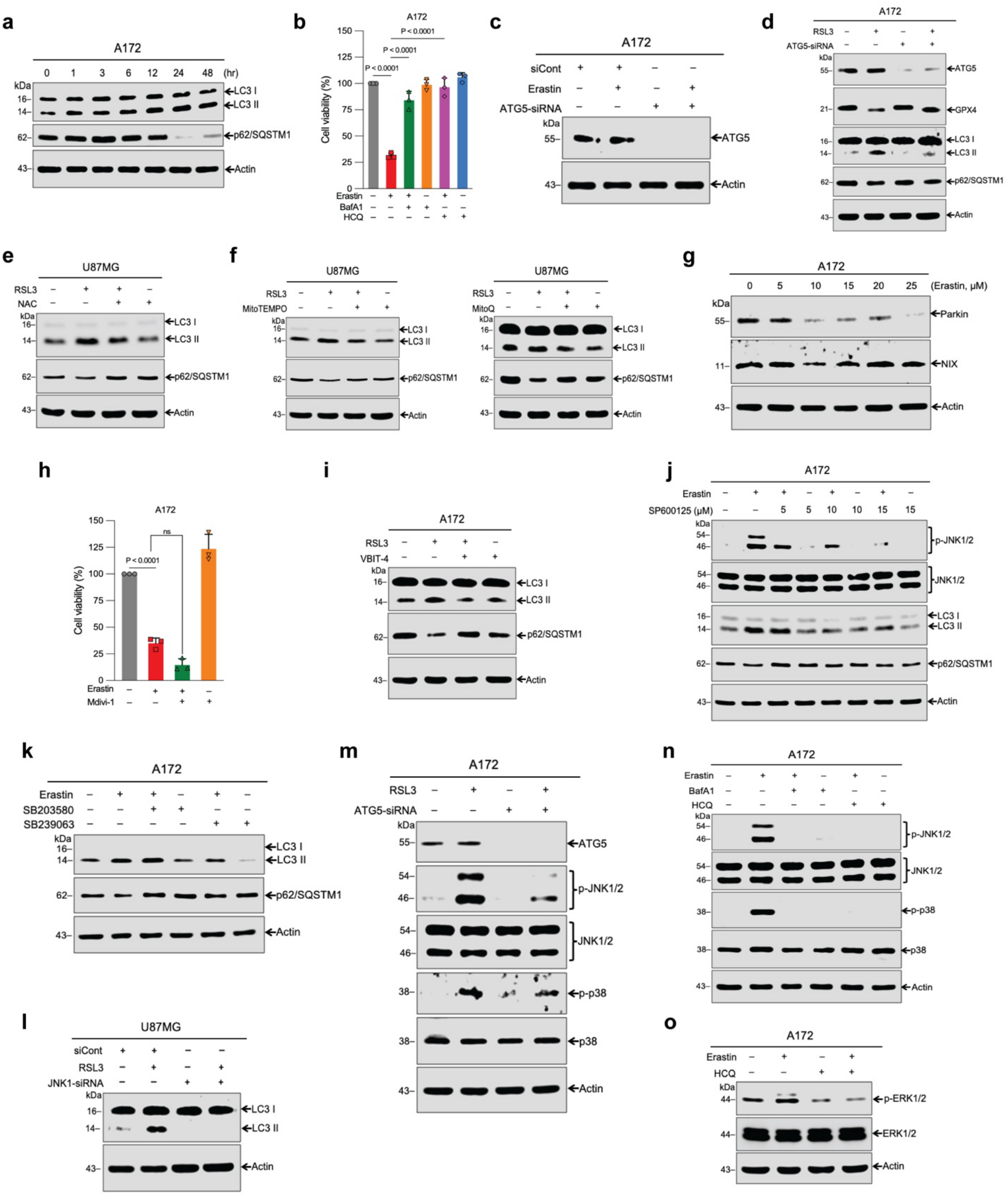
Interplay of mitochondrial ROS, MAPK signaling and autophagy during ferroptosis. **a** A172 cells were treated with erastin (10 µM) for the indicated times. Immunoblot analysis of LC3 and p62/SQSTM1. **b** A172 cells were treated with erastin (10 µM, 24 h) with or without BafA1 (250 nM) or HCQ (5 µM). Cell viability (MTT assay). **c**, **d** A172 cells transfected with *ATG5* siRNA or non-targeting control. **c** Immunoblot validation of *ATG5* knockdown efficiency. **d** Immunoblot analysis of ATG5, GPX4, LC3 and p62/SQSTM1 after treatment with RSL3 (2 µM, 3 h). **e**, **f** Immunoblot analysis of LC3 and p62/SQSTM1 in U87MG cells pretreated with NAC (2.5 mM; **e**) or MitoTEMPO (10 µM) or MitoQ (1 µM; **f**), then treated with RSL3 (2 µM, 3 h). **g** Immunoblot analysis of Parkin and NIX in A172 cells treated with erastin at the indicated concentrations for 24 h. **h** Cell viability (MTT assay) in A172 cells treated with erastin (10 µM, 24 h) with or without Mdivi-1 (5 µM). **i**-**k** Immunoblot analysis of phosphorylated and total JNK, and LC3 and p62/SQSTM1 in A172 cells treated with RSL3 (2 µM, 3 h; **i**) or erastin (10 µM, 24 h; **j, k**) with or without VBIT-4 (10 µM; **i**), SP600125 (JNK, 15 µM; **j**), or SB203580 (15 µM) or SB239063 (15 µM; **k**). **l**-**o** Immunoblot analysis in A172 cells transfected with JNK siRNA (**l**) or *ATG5* siRNA (**m**) and treated with RSL3 (2 µM, 3 h), or treated with erastin (10 µM, 24 h) with or without BafA1 (250 nM) or HCQ (5 µM) (**n**, **o**). **l** LC3. **m**-**o** Phosphorylated and total JNK, p38 and ERK1/2. β-actin served as a loading control; blots are representative of three independent experiments, with uncropped images in the Source Data file. Quantitative data in **b** and **h** are mean ± s.d. of *n* = 3 independent experiments; one-way ANOVA with Bonferroni’s post hoc test.

**Supplementary Figure 7.**
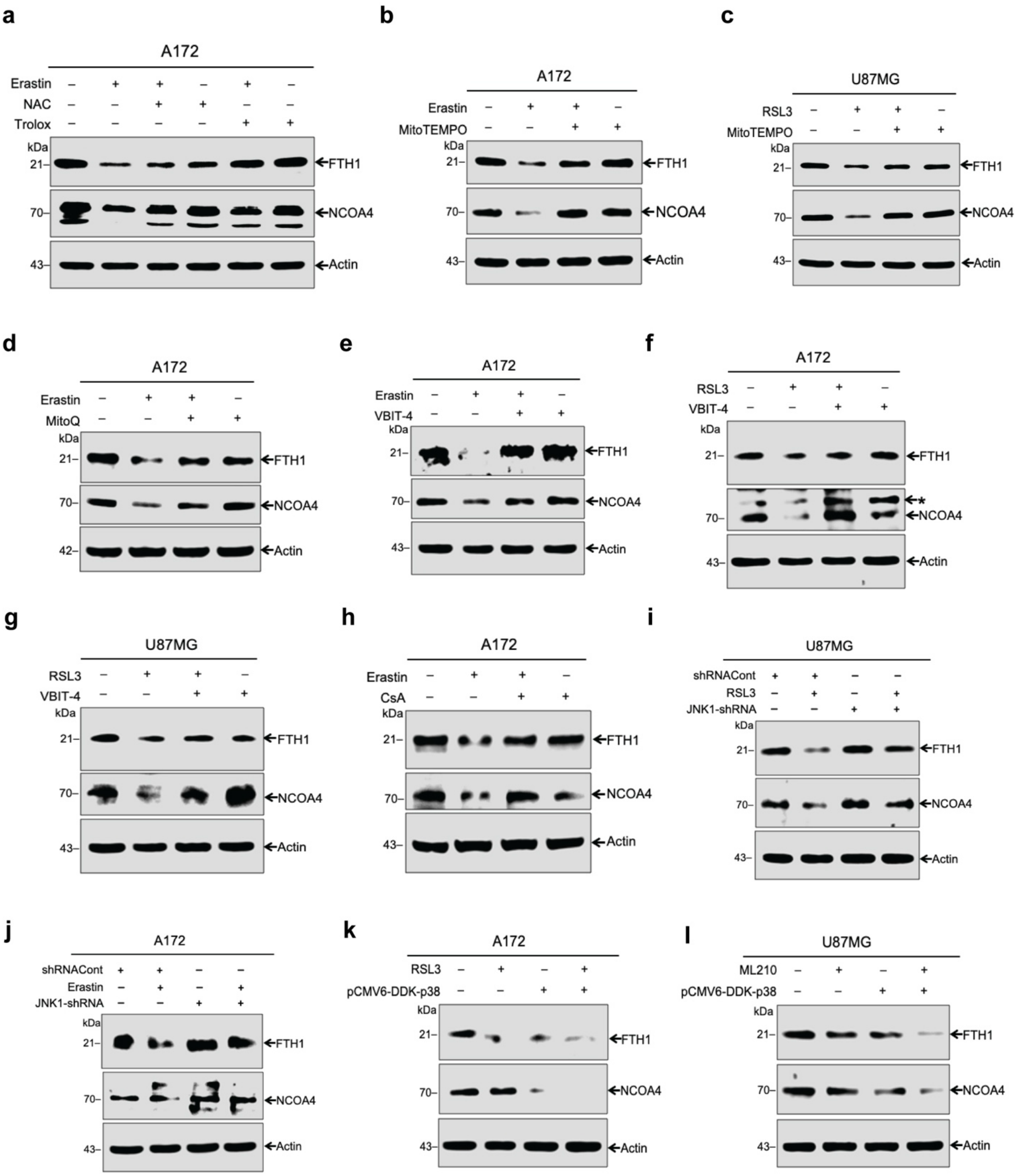
Mitochondrial ROS, VDAC1 oligomerization, permeability transition, and MAPK signaling regulate FTH1 and NCOA4 turnover. **a** Immunoblot analysis of FTH1 and NCOA4 in A172 cells pretreated with NAC (2.5 mM) or Trolox (1 mM) and then treated with erastin (10 µM, 24 h). **b**-**h** Immunoblot analysis of FTH1 and NCOA4 in A172 and U87MG treated with erastin (10 µM, 24 h) or RSL3 (2 µM, 3 h) in the presence or absence of MitoTEMPO (10 µM; **b**, **c**), MitoQ (2 µM; **d**), VBIT-4 (10 µM; **e**-**g**), or CsA (10 µM; **h**). **i**, **j** Immunoblot analysis of FTH1 and NCOA4 in stably transduced with shJNK1 in U87MG and A172 cells and treated with RSL3 (2 µM, 3 h; **i**) or erastin (10 µM, 24 h; **j**). **k**, **l** Immunoblot analysis of FTH1 and NCOA4 in A172 and U87MG cells transfected with pCMV6-DDK-p38 and treated with RSL3 (2 µM, 3 h; **k**) or ML210 (2.5 µM, 3 h; **l**). β-actin served as a loading control. Blots are representative of three independent experiments, with uncropped images in the Source Data file.

**Supplementary Figure 8.**
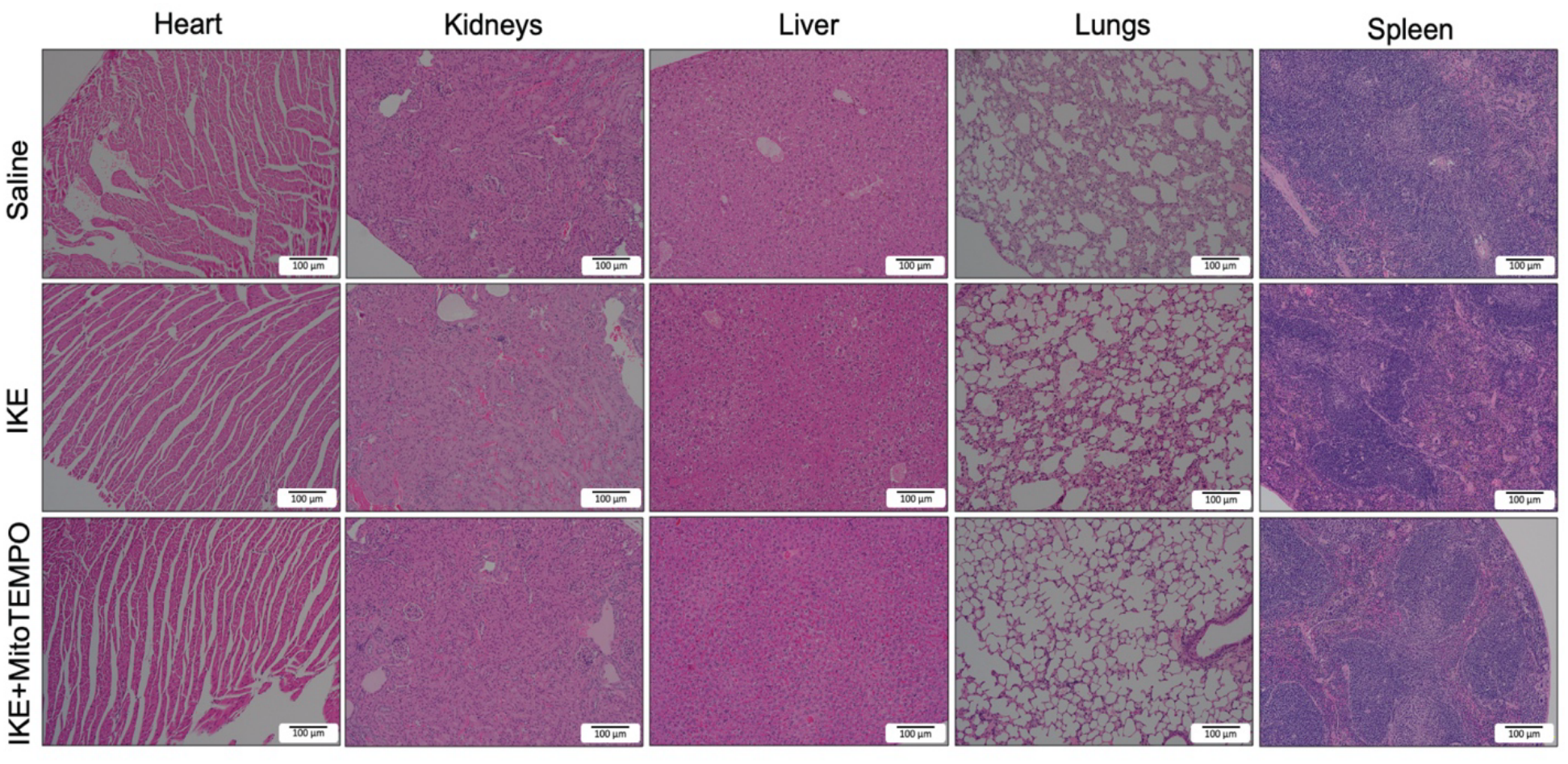
No overt histopathological changes in major organs after IKE or IKE plus MitoTEMPO treatment. Representative hematoxylin and eosin (H&E)-stained sections of heart, kidney, liver, lung, and spleen, collected at the experimental endpoint from A172 xenograft-bearing mice treated for 30 days with saline, IKE (23 mg kg^-^¹), or IKE (23 mg kg^-^¹) plus MitoTEMPO (0.7 mg kg^-^¹). Images are representative of 4 mice per group. Scale bar, 100 µm.

**Supplementary Table 1a.**
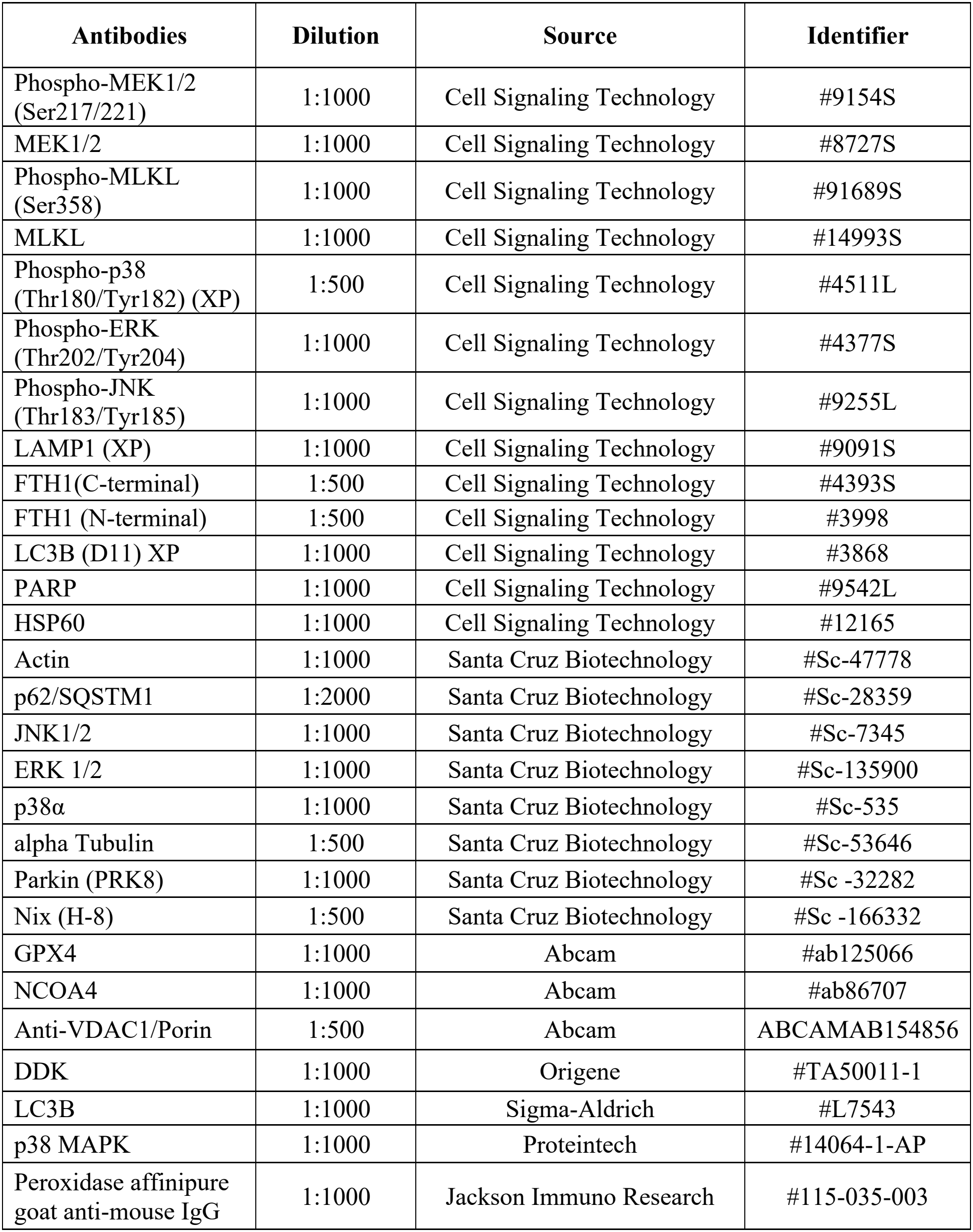
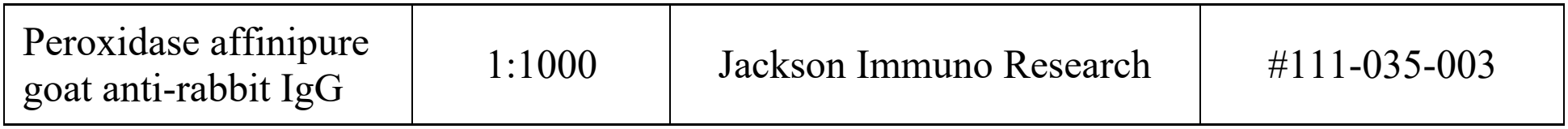
Antibodies used in this study.

| **Antibodies** | **Dilution** | **Source** | **Identifier** |
|---|---|---|---|
| Phospho-MEK1/2 (Ser217/221) | 1:1000 | Cell Signaling Technology | #9154S |
| MEK1/2 | 1:1000 | Cell Signaling Technology | #8727S |
| Phospho-MLKL (Ser358) | 1:1000 | Cell Signaling Technology | #91689S |
| MLKL | 1:1000 | Cell Signaling Technology | #14993S |
| Phospho-p38 (Thr180/Tyr182) (XP) | 1:500 | Cell Signaling Technology | #4511L |
| Phospho-ERK (Thr202/Tyr204) | 1:1000 | Cell Signaling Technology | #4377S |
| Phospho-JNK (Thr183/Tyr185) | 1:1000 | Cell Signaling Technology | #9255L |
| LAMP1 (XP) | 1:1000 | Cell Signaling Technology | #9091S |
| FTH1(C-terminal) | 1:500 | Cell Signaling Technology | #4393S |
| FTH1 (N-terminal) | 1:500 | Cell Signaling Technology | #3998 |
| LC3B (D11) XP | 1:1000 | Cell Signaling Technology | #3868 |
| PARP | 1:1000 | Cell Signaling Technology | #9542L |
| HSP60 | 1:1000 | Cell Signaling Technology | #12165 |
| Actin | 1:1000 | Santa Cruz Biotechnology | #Sc-47778 |
| p62/SQSTM1 | 1:2000 | Santa Cruz Biotechnology | #Sc-28359 |
| JNK1/2 | 1:1000 | Santa Cruz Biotechnology | #Sc-7345 |
| ERK 1/2 | 1:1000 | Santa Cruz Biotechnology | #Sc-135900 |
| p38α | 1:1000 | Santa Cruz Biotechnology | #Sc-535 |
| alpha Tubulin | 1:500 | Santa Cruz Biotechnology | #Sc-53646 |
| Parkin (PRK8) | 1:1000 | Santa Cruz Biotechnology | #Sc -32282 |
| Nix (H-8) | 1:500 | Santa Cruz Biotechnology | #Sc -166332 |
| GPX4 | 1:1000 | Abcam | #ab125066 |
| NCOA4 | 1:1000 | Abcam | #ab86707 |
| Anti-VDAC1/Porin | 1:500 | Abcam | ABCAMAB154856 |
| DDK | 1:1000 | Origene | #TA50011-1 |
| LC3B | 1:1000 | Sigma-Aldrich | #L7543 |
| p38 MAPK | 1:1000 | Proteintech | #14064-1-AP |
| Peroxidase affinipure goat anti-mouse IgG | 1:1000 | Jackson Immuno Research | #115-035-003 |
| Peroxidase affinipure goat anti-rabbit IgG | 1:1000 | Jackson Immuno Research | #111-035-003 |

**Supplementary Table 1b.**
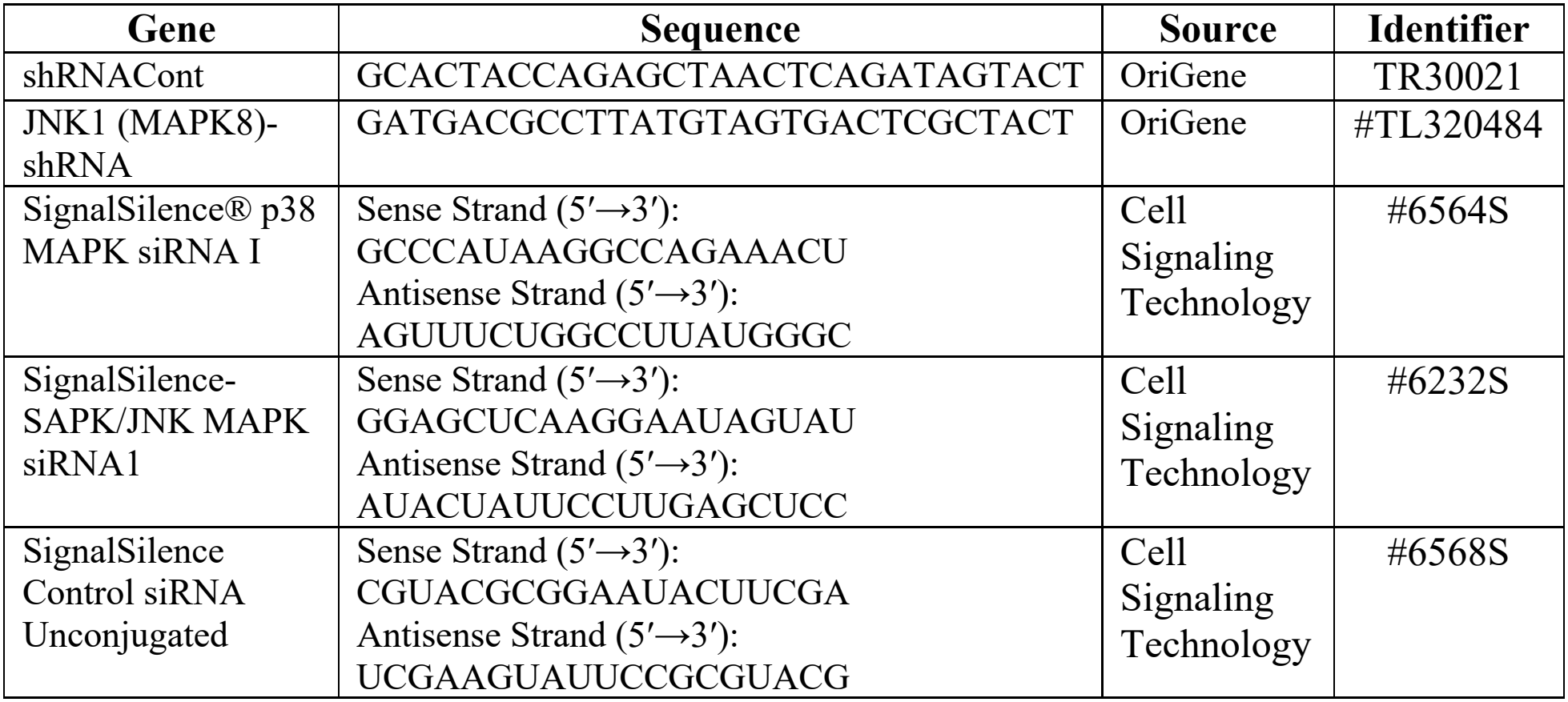
Sequences used for siRNA and shRNA-mediated knockdown of targeted genes.

